# Rapid reshaping of mosquito olfactory circuits during specialization on human hosts

**DOI:** 10.64898/2026.12.09.772626

**Authors:** Lukas Weiss, David Tian, Maia M. Weintraub, Andrew Salmons, Sarah E. Maguire, Zhilei Zhao, Carolyn S. McBride

**Affiliations:** Princeton Neuroscience Institute, Princeton University, Princeton, NJ 08544 USA; Department of Ecology & Evolutionary Biology, Princeton University, Princeton, NJ 08544 USA

## Abstract

The neural changes associated with behavioral evolution are typically examined in taxa that diverged hundreds of thousands to millions of years ago, yet substantial changes in behavior can evolve in just a few thousand years. How do neural circuits change across such short timescales? Here we address this question in a derived subspecies of the dengue mosquito *Aedes aegypti* that evolved a strong preference for human odor within the last 5,000 years. We focus in particular on the size of olfactory glomeruli in the antennal lobe, each of which represents the target of a single sensory neuron population. In a survey of anatomical variation across five *Ae. aegypti* strains, we find that human specialization has been accompanied by a surprisingly broad reshaping of glomerular volumes, involving at least a dozen individual size expansions and contractions. Two glomeruli previously implicated in human preference are both among those that have expanded, consistent with the hypothesis that the changes directly contribute to host-seeking behavior. Moreover, the ten largest expansions all involve sensory neurons expressing the olfactory co-receptor ORco, and new knockout experiments show that ORco+ neurons are critical for human odor preference in both derived and ancestral subspecies. While the changes we document are highly distributed, they are individually modest and lack the conspicuous outliers observed in *Drosophila sechellia*, an insect specialist that is 50-100 times older. We hypothesize that circuit evolution in human specialist *Ae. aegypti* is currently constrained by the genetic variation present in ancestral populations, but that, over time, new mutations may facilitate more dramatic expansions or contractions of a few key olfactory pathways.

## Introduction

Animal behaviors are continuously evolving to meet the demands of new ecological and social environments, and recent years have seen a surge of interest in understanding how such evolution occurs at the underlying cellular and circuit level. Comparative work in taxa that diverged hundreds of thousands to hundreds of millions of years ago (Fig. 1A) reveals a variety of potential mechanisms. Wholescale changes such as the birth of new brain regions and central cell types often separate taxa on the longest timescales ^1–3^, while existing pathways are more likely to be modified or repurposed across shorter periods of time ^4–7^.

**Figure 1.**
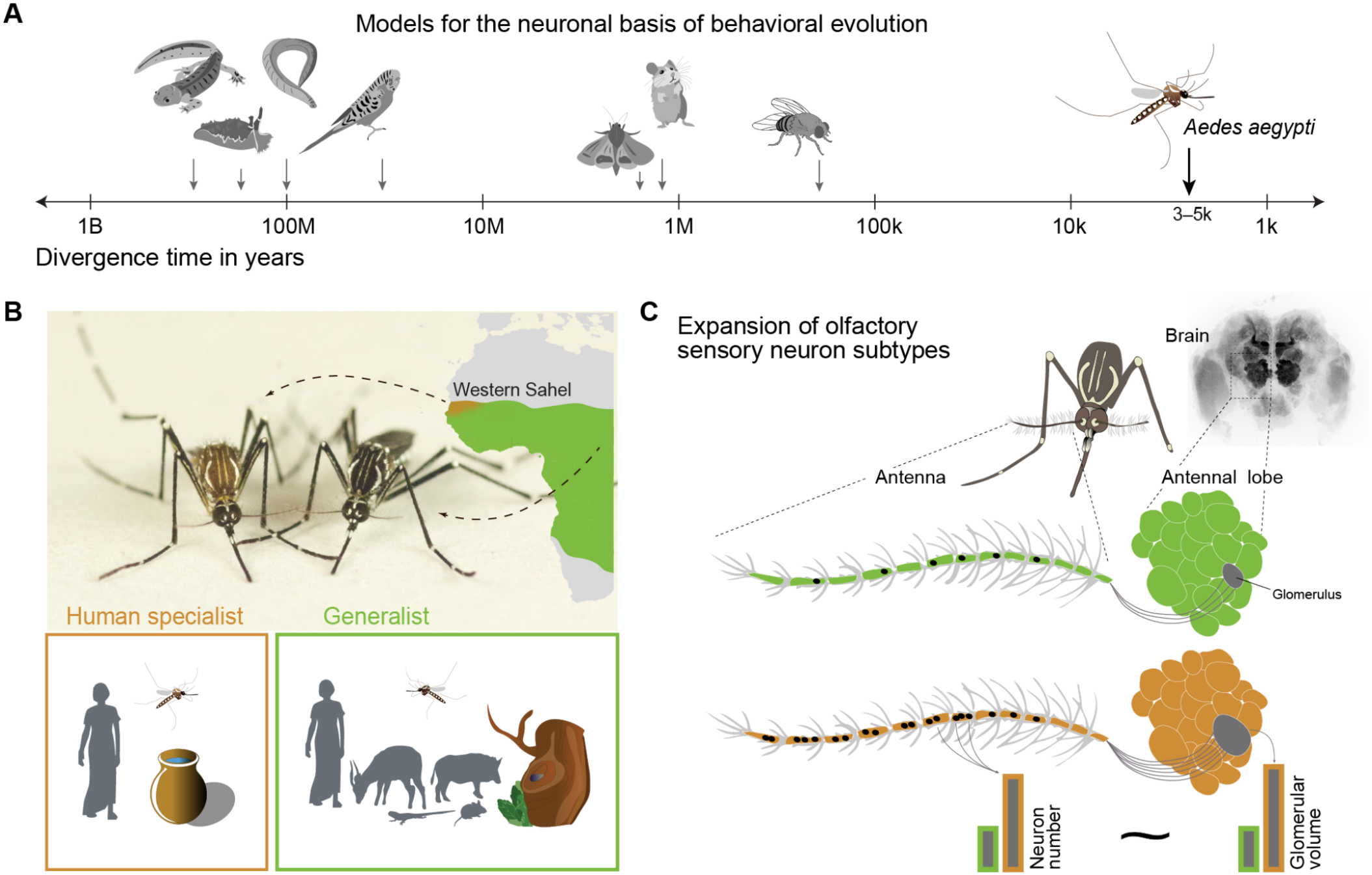
Evolution of olfactory circuits in human-specialized *Aedes aegypti* mosquitoes. (A) Divergence times of various model systems used to study the evolution of neuronal circuits: tetrapod pallial circuits (∼350M years divergence) ^3^, nudibranch swimming circuit (∼100M years) ^1^, nematode feeding circuits (∼100M years) ^2^, bird vocal learning circuits (∼50M years) ^28^, moth pheromone circuits (∼2.5M years) ^4,29^, deer mouse parental care ^30^ and escape circuits (1-2M years)^7^, *D. sechellia* noni fruit olfactory circuits (∼250k years) ^14,17,18,20^. *Ae. aegypti* human host specialization, the focus of this study, occurred much more recently (3–5k years) ^22,23,25^. (B) Geographic origin, host preference, and breeding ecology of *Ae. aegypti* subspecies. The ancestral subspecies (green), which occupies most of sub-Saharan Africa, is a generalist that opportunistically feeds on a range of animal hosts and breeds in a variety of natural and artificial containers of water, including tree holes. A human-specialized subspecies (brown) evolved in the West African Sahel before spreading throughout the global tropics (see also Fig. 2A); these human specialists show a strong preference for human hosts and primarily breed in human-made containers. (C) Schematic of one type of evolutionary change commonly observed in insect olfactory systems and specifically examined in this study—changes in the size of antennal lobe glomeruli driven by associated changes in the number of olfactory sensory neurons (OSNs) within discrete, receptor-defined subtypes.

Many well studied examples of circuit evolution across short timescales come from insect olfactory systems ^5,8,9^. Insects detect odors using thousands of olfactory sensory neurons (OSNs) scattered across their antennae and maxillary palps ^10^. These neurons typically fall into 50-100 discrete subtypes, each expressing a specific receptor or set of receptors and targeting a unique glomerulus in the antennal lobe of the brain ^11–13^. The number and tuning of the neurons within each subtype are evolutionarily labile, often changing as species evolve new odor preferences ^5,9,14–16^. For example, the specialist fly *Drosophila sechellia* has famously evolved a strong preference for noni fruit ^14,17^, which stems, in part, from the expansion and/or re-tuning of 3-4 key OSN subtypes ^18–20^. The changes in tuning make individual neurons more sensitive to noni fruit volatiles, while the increases in OSN number have been linked to reduced adaptation in downstream circuits and more persistent noni odor tracking ^21^.

*D. sechellia* evolved to specialize on noni fruit over the past 250 thousand years and thus illustrates the ability of evolution to reshape circuits across one of the shortest evolutionary timescales studied to date (Fig. 1A). Yet we know that new behaviors, including new host odor preferences, can evolve even more quickly. For example, a derived subspecies of the dengue mosquito *Aedes aegypti* evolved to specialize in biting humans in the Sahel of West Africa within the last 3–5 thousand years (Fig. 1B) ^22–25^, a period of time that is 50–100 times shorter than the one separating *D. sechellia* from its closest relatives (Fig. 1A). While females of the ancestral generalist subspecies opportunistically bite a wide variety of vertebrate animals, derived human-specialist females specifically seek humans and display a preference for human skin odor that is arguably as strong as that of *D. sechellia* for noni fruit odor ^24,26,27^. How do olfactory circuits evolve in just a few thousand years? Do we see the same types of changes that have been documented in *D. sechellia* and other insects? And, if so, how do they differ in character or degree?

Here, we traced and reconstructed the antennal lobes of females from five geographically distinct strains of *Ae*.*aegypti* spanning the transition from ancestral generalists to human specialists and quantify glomerular volumes as a proxy for OSN numbers and the relative weighting of distinct olfactory pathways (Fig. 1C). We show that human specialization is associated with a broad redistribution of glomerular volumes, including preferential expansion of ORco-expressing pathways and glomeruli previously implicated in human odor preference. While broad in scope, the individual changes we document are significantly smaller than those seen in older taxa, suggesting that evolution is currently constrained by the genetic variation present in ancestral populations and that, given time, new mutations may facilitate more dramatic expansions or contractions of a few key pathways.

## Results

### Glomerular volumes covary with host odor preference across *Ae. aegypti* strains and subspecies

The evolution of new olfactory behaviors has been linked to the reallocation of neural resources across sensory neuron subtypes and associated glomeruli on the timescale of hundreds of thousands of years. To understand whether similar changes can occur on shorter timescales, we surveyed antennal lobe structure in females from five strains of *Ae. aegypti* mosquitoes sampled from around the world (Fig. 2A). The five strains included two belonging to the human specialist subspecies (*Ae. ae. aegypti*: ORL, T51) and three belonging to the ancestral generalist subspecies (*Ae. ae. formosus*: K66, ZIK, FCV). One specialist strain was bred in captivity for 100+ generations (ORL)^31^, while the other four strains were recently established from field collections (2–6 generations at the time of data collection; see Methods) and may better represent natural variation. We first confirmed the host-odor preference of each strain in a two-choice olfactometer using a human arm and guinea pig as odor sources (Fig. 2B). Consistent with prior work ^24,26,27^, both specialists strongly preferred human odor, while the generalists ranged from strongly animal-preferring to no clear preference (Fig. 2B).

**Figure 2.**
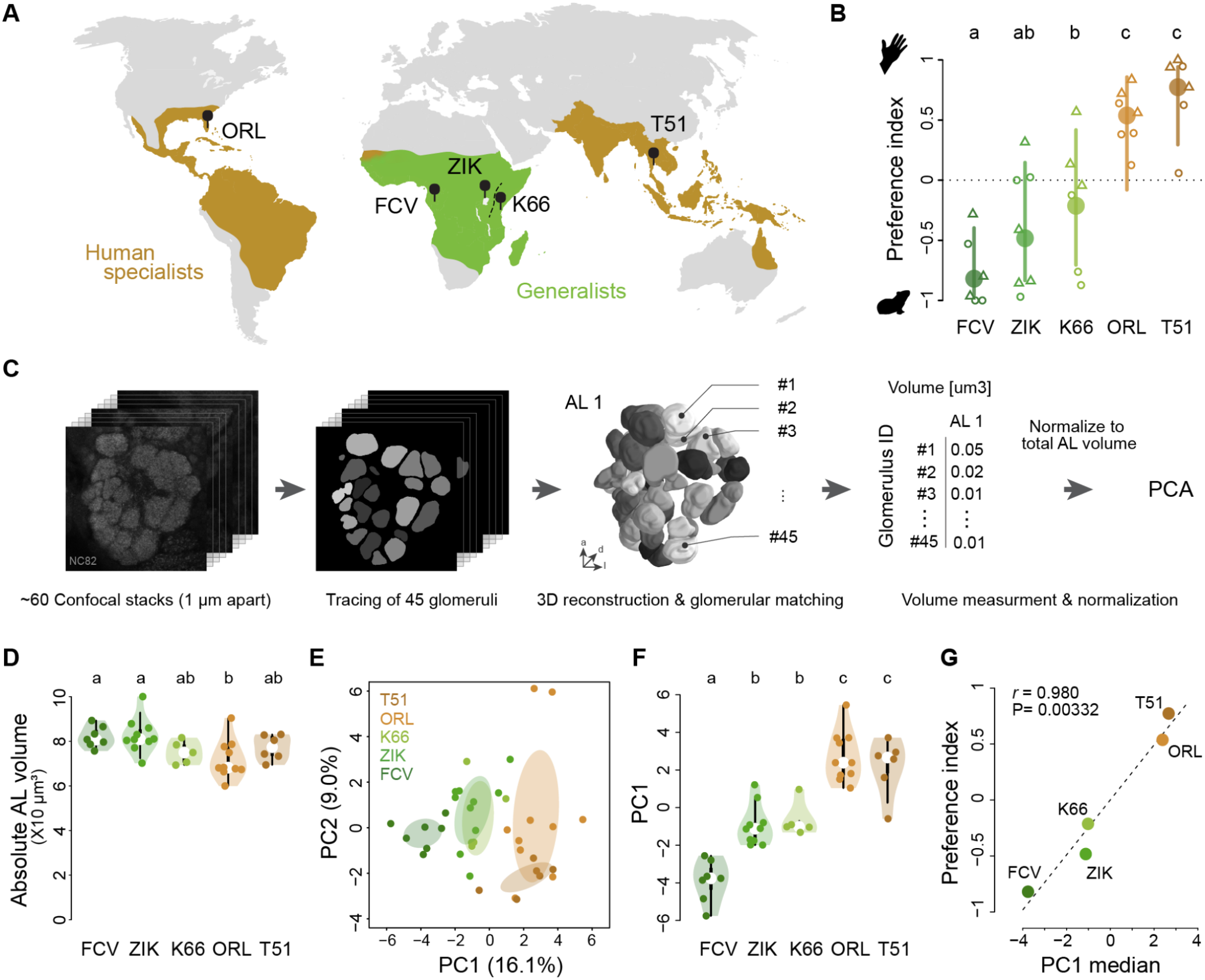
Changes in glomerular volume closely track the evolution of host-odor preference across *Ae. aegypti* strains and subspecies. (A) Global distribution of *Ae. aegypti* subspecies and sampling locations of five strains used in this study. The dashed line in East Africa marks the Great Rift Valley, a geographic barrier that is associated with a deep evolutionary split within the generalist subspecies. (B) Host odor preference across strains measured in a two-choice olfactometer assay (guinea pig vs. human arm). Strains span a continuum from strongly animal-preferring (FCV) to strongly human-preferring (ORL, T51). Open circles and triangles represent individual trials (n=6–7 per strain) with two different human subjects. Mean ± 95% confidence intervals are estimated from a generalized linear mixed model (GLMM); letters indicate significance groups based on Tukey-adjusted pairwise comparisons of estimated marginal means, p<0.05. (C) Analysis pipeline for quantifying glomerular size. (D) Total antennal lobe volume, calculated as the sum of the 45 matched and measured glomerular volumes. Points represent individual mosquito brains (FCV, n=7; ZIK, n=10; K66, n=5; ORL, n=10; T51, n=6). Violin plots show distributions, with medians and interquartile ranges indicated. Letters indicate significant differences between strains (one-way ANOVA followed by Tukey-adjusted pairwise comparisons, p<0.05). (E) PCA of relative glomerular volumes. Points represent individual brains and shaded ovals indicate one-standard-deviation covariance ellipses around each strain’s centroid. Strains occupy distinct regions in PC space, revealing consistent differences in glomerular organization. (F) Distribution of PC1 scores for each strain. Points represent individual brains; violin plots show score distributions, with medians and interquartile ranges indicated. Letters indicate significant differences between strains (one-way ANOVA followed by Tukey-adjusted pairwise comparisons, p<0.05). (G) Relationship between PC1 and host preference. Dots indicate the averaged PC1 values and measured host preference index of each strain. The dashed line indicates prediction from linear regression. Significance assessed using Pearson correlation.

We next reconstructed antennal lobe glomeruli in 5–10 females from each strain by staining brains with a neuropil antibody, collecting high-resolution confocal stacks, and manually tracing each glomerulus (Fig. 2C, Fig. S1). There is currently no consensus on the total number of olfactory glomeruli in *Ae. aegypti* females. An early anatomical atlas identified approximately 60 glomeruli ^32^, while later studies proposed more than 70–80 ^33,34^, and recent snRNAseq-based molecular analyses predict the presence of roughly 65 ^35^. The discrepancies primarily involve an area of the antennal lobe previously called the Johnston’s organ center (JOC ^32^, Fig. S1), which we excluded from our analysis. We also excluded a subset of glomeruli outside the JOC that showed high inter-individual variability and could not be reliably matched across brains. Using the Ignell atlas nomenclature as a reference ^32^, we ultimately focused on 45 glomeruli (two thirds of the estimated total) that could be consistently identified and matched across all individuals (Fig. S1, Fig. S2A–I, see File S1 for the interactive atlas).

The antennal lobes of generalist and specialist mosquitoes showed similar overall architecture and scaling. Both absolute antennal lobe volume and antennal lobe volume relative to whole-brain size varied across strains, but not in a way that could be readily linked to human specialization (Fig. 2D, Fig. S2J). More specifically, the lab strain ORL stood out as having a somewhat smaller antennal lobe, which may reflect adaptation to laboratory conditions or other rearing-related artifacts. Glomerular positions were also highly stereotyped across strains (Fig. S2A–F; Pearson r=0.97–0.99), with the caveat that stereotyped position was a prerequisite to matching across brains and, therefore, to inclusion in the analysis.

We next examined variation in the relative size of individual glomeruli using a Principal component analysis (PCA). More specifically, we normalized each glomerulus by the summed volume of the 45 identified glomeruli within a given brain (Fig. 2C) and then performed a PCA on the resulting size matrix (45 glomeruli × 38 brains) to identify the major axes of anatomical variation. Strikingly, generalist and specialist mosquitoes separated cleanly along the first principal component (PC1), which explained approximately 16% of total anatomical variation (Fig. 2E–F, Fig. S2K–L). Differences in behavior among the three generalist strains were also mirrored by PC1 values, with females from the strongly animal-preferring FCV strain having significantly lower values than females from the two strains with weaker animal-preference (Fig. 2E–F). Together, these differences resulted in a tight correlation between median PC1 value and behavior across strains (Fig. 2G; linear regression r=0.98, p<0.005). In other words, the major axis of glomerulus size variation closely tracked the behavioral continuum from animal to human preference, suggesting that changes in glomerulus size contribute directly to behavior.

### Two glomeruli sensitive to human-enriched volatiles are among those that have expanded in human specialists

We next asked whether any glomeruli with known function contribute to the anatomical separation of strains and subspecies observed in the PCA. Only a handful of glomeruli have been matched with corresponding OSNs, receptors, and/or chemical ligands in *Ae. aegypti* (Fig. 3A).

**Figure 3.**
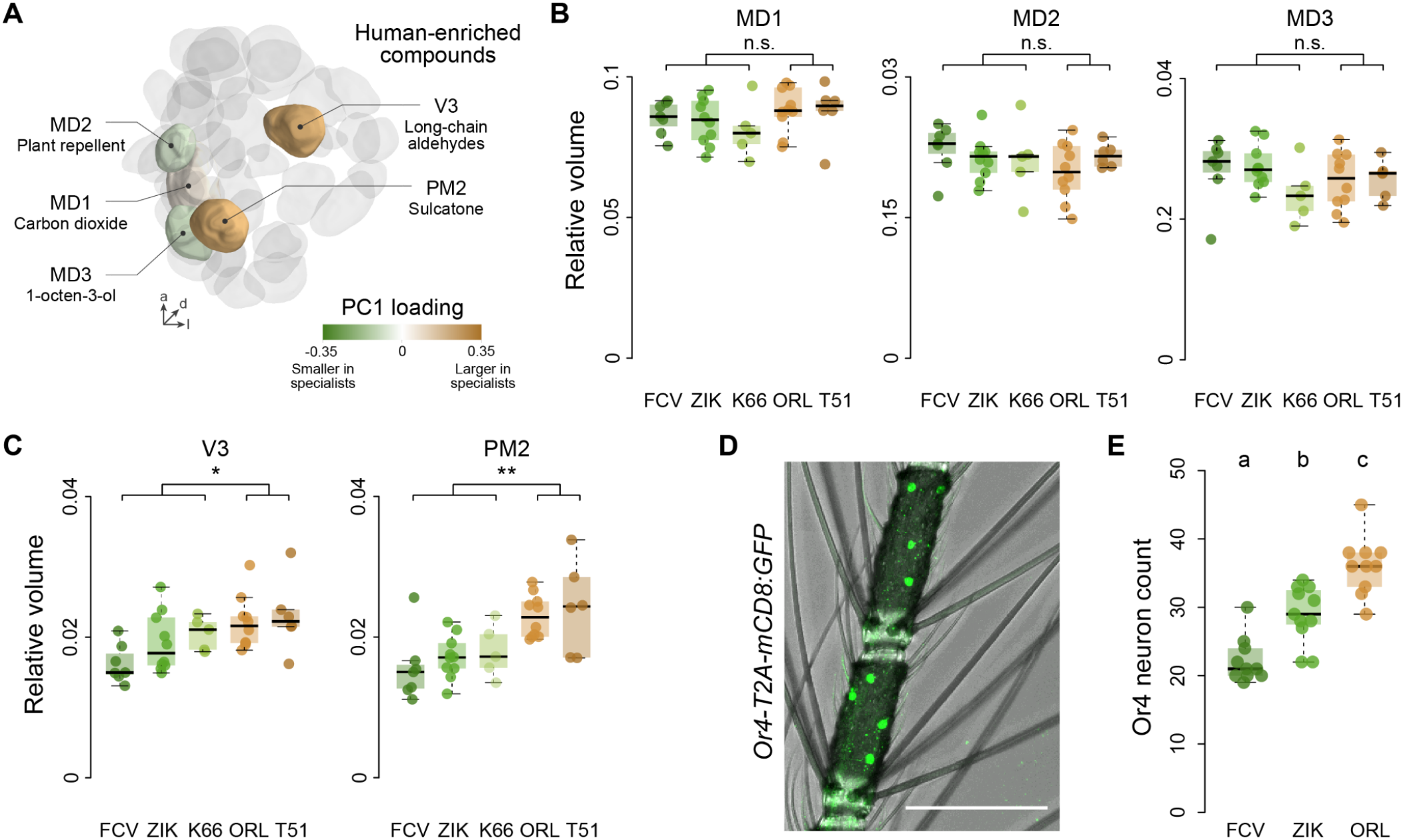
Two glomeruli sensitive to human-enriched volatiles are among those that have expanded in human specialists. (A–C) PC1 loadings (A) and relative volumes (B–C) of glomeruli that we can definitively link to ecologically relevant ligands. Two glomeruli that detect human-enriched compounds (V3, PM2) show high positive loadings and are significantly larger in specialists than in generalists (Wilcoxon rank-sum test, FDR corrected, * p<0.05, ** p<0.01). Three glomeruli that detect other compounds (MD1, MD2, MD3) have modest loadings and do not differ consistently between subspecies. (D) Confocal image of anti-GFP staining (green) of the antenna of an *Or4-T2A-mCD8:GFP* female, showing multiple Or4-expressing neurons per segment. The imaged female had an ORL genetic background; the construct was also introgressed into FCV and ZIK. Scale bar, 100μm. (E) Quantification of Or4 neuron number across strains (FCV, n=10; ZIK, n=11; ORL, n=10). Points represent one antenna per female; boxplots highlight median and interquartile range. Letters indicate significant differences between strains (one-way ANOVA followed by Tukey-adjusted pairwise comparisons, p<0.05).

Glomeruli MD1, MD2, and MD3 are targeted by OSNs housed on the maxillary palp; these sense carbon dioxide, 1-octen-3-ol, and borneol, respectively ^32,36–39^. Carbon dioxide and 1-octen-3-ol are both emitted by vertebrate hosts, but neither is specifically associated with humans ^37,40^, and borneol is a plant-derived repellent ^39^. Consistent with these generalized functions, the palp glomeruli have relatively small loadings on PC1 (Fig. 3A) and do not differ in volume across strains in a way that can be explained by host preference behavior (Fig. 3B).

In contrast to the three palp glomeruli, two antennal glomeruli have been specifically linked to human odor responses. Glomerulus V3 is selectively tuned to two long-chain aldehydes enriched in human odor (Fig. 3A) ^41,42^ and was significantly more sensitive to human odor than to animal odor in a neural imaging study ^41^. Similarly, early neurogenetic work identified the odorant receptor *Or4* as a candidate underlying host preference evolution in *Ae. aegypti* ^27^. *Or4* detects the human-enriched compound sulcatone, and human-preferring mosquitoes tend to carry *Or4* alleles that are both more sensitive and more highly expressed than those carried by animal-preferring individuals ^27^. More recently, a genetic driver line targeting the *Or4* locus allowed *Or4*-expressing sensory neurons to be traced to a single target glomerulus ^35^ that we here identify as PM2 based on matching to the anatomical atlas ^32^. Remarkably, both V3 and PM2 show a clear positive loading on PC1 (Fig. 3A) and vary in relative volume across strains in a way that closely tracks behavior (Fig. 3C). They are the largest in females of the human specialist strains and smallest in females of the most animal-preferring generalist strain.

Expansion of the PM2 and V3 glomeruli may reflect increases in the number of corresponding OSNs at the periphery. We have no way to test this hypothesis for V3 since we do not know which receptors are expressed in those neurons and cannot label them on antennae. However, the *Or4* neurons that target PM2 can be labeled via RNA *in situ* or genetic knock-in. RNA *in situ* is complicated by the fact that *Or4* coding sequences vary greatly across individuals and strains ^27^, potentially disrupting probe hybridization and causing miscounts. We therefore used CRISPR/Cas9 to generate an *Or4-T2A-mCD8:GFP* knock-in reporter line in which GFP is expressed directly from the endogenous *Or4* locus (Fig. S3A–B). Unlike a previously published *Or4-T2A-QF2* driver line ^35^, this design allows visualization of *Or4* neurons using a single genetic cassette (Fig. S3A) that can be introgressed into other genetic backgrounds.

We generated the new *Or4* reporter in the ORL background, confirmed labelling of the PM2 glomerulus (Fig. S3B), and then introgressed the construct into the ZIK and FCV strains via seven generations of backcrossing (Fig. S3C). Low coverage, whole-genome shotgun sequencing confirmed successful introgression, with most of the genome dominated by native FCV (Fig. S3D) or ZIK (Fig. S3E) alleles aside from the region surrounding the *Or4* locus on chromosome 1 (Fig. S3D,E). We then used the new lines to count GFP+ *Or4* neurons on antennae (Fig. 3D). Human-preferring ORL females had the most *Or4* neurons, while animal-preferring FCV females had the fewest, and ZIK females were intermediate (Fig. 3E). The differences in *Or4* neuron number thus closely recapitulate the differences in PM2 glomerulus volume (Fig. 3C, right), supporting the hypothesis that observed variation in glomerular volumes is largely driven by underlying changes in sensory neuron numbers.

### Changes in glomerular volumes extend beyond one or two glomeruli to broadly enhance ORco+ pathways

Anatomical divergence between human- and animal-preferring strains of *Ae. aegypti* may be driven by large changes in the size of a few key glomeruli, such as V3 and PM2, or by modest changes in many glomeruli. To explore these alternatives, we inspected the distribution of glomerular loadings on PC1 from the anatomical comparison (Fig. 2E). These loadings indicate the extent to which each glomerulus contributes to the variation that separates human- and animal-preferring strains. If only a few glomeruli contribute, we would expect to see a skewed distribution with a small number of exceptionally large positive or negative values. Instead, PC1 loadings formed a relatively continuous distribution (Fig. 4A); no glomeruli stood out as being dramatically smaller in more human-preferring strains (large negative values), and V3 and PM2 were in a sizable group of 10 glomeruli that were distinctly larger in human-preferring strains (large positive values) (Fig. 4A).

**Figure 4.**
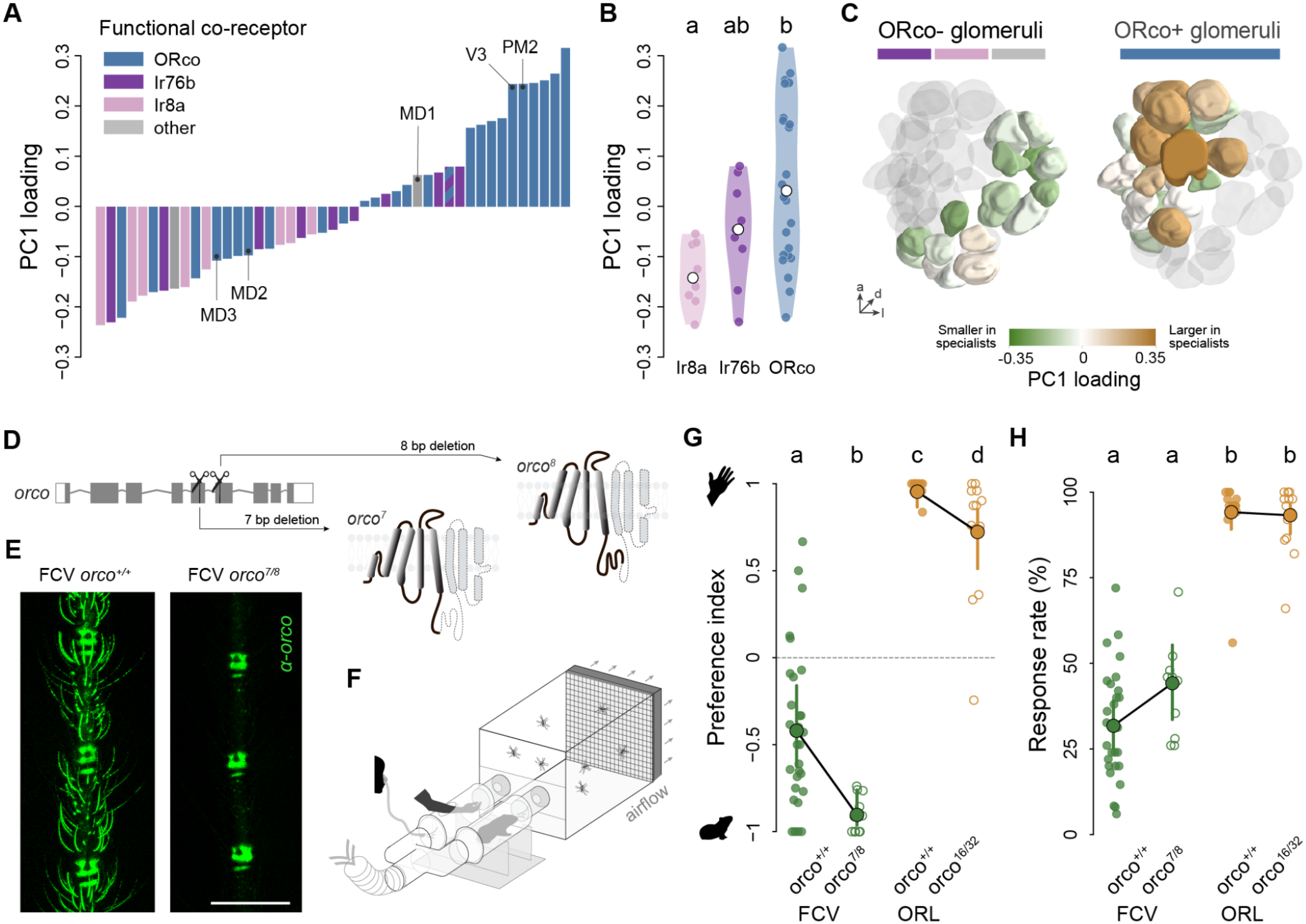
ORco+ pathways are preferentially expanded in specialists and increase preference for humans across strains. (A–B) Distribution of PC1 loadings across glomeruli. Color indicates the functionally relevant co-receptor(s) associated with each glomerulus (see Methods). Glomeruli with high positive PC1 loadings are all ORco+. (C) Antennal lobe reconstruction mapping PC1 loadings to individual ORco- (left) and ORco+ (right) glomeruli. (D) Strategy used to generate *orco* knockout alleles in the FCV strain. CRISPR-Cas9 injections with two guide RNAs produced independent 7bp and 8bp frameshifting deletions. Protein schematics show predicted truncations in ORco. (E) Validation of *orco* knock-out via confocal immunohistochemistry. ORco protein is present in the sensory hairs of wildtype FCV females (left), but not heteroallelic knockout females (right). Scale bar, 100μm (F) Two-port olfactometer used to assess the olfactory behavior of *orco* mutants. (G–H) Host preference (G) and overall response rate (H) of wild-type and *orco* mutant mosquitoes. Points represent individual trials with 20-50 mosquitoes each. Thick lines connect mean values for wild-type and mutant genotypes within each strain. Mean ± 95% confidence intervals are estimated from a generalized linear mixed model (GLMM); letters indicate significance groups based on Tukey-adjusted pairwise comparisons of estimated marginal means, p<0.05.

We can also quantify changes in glomerular volume by treating generalist and specialist strains as two discrete groups and calculating log_2_ fold changes in relative volume (specialist/generalist), such that a value of +1 indicates a doubling and a value of −1 indicates a halving. This approach ignores behavioral variation among the three generalists (Fig. 2B), but can be easier to interpret. As expected, log_2_ fold change values were strongly correlated with PC1 loadings and also showed a more or less continuous distribution (Fig. S4C–D; Pearson’s r=0.9). Fourteen glomeruli—about one third of those examined—showed significant increases or decreases in relative volume (Wilcoxon rank-sum test, FDR corrected p<0.05; Fig. S4A–C), but the magnitude of these changes was modest, with log_2_ fold changes ranging from −0.66 to +0.48, corresponding to a 36.7% decrease to a 39.2% increase in relative volume. Together, our results indicate that human specialization is associated with a broad reshaping of glomerular volumes rather than dramatic expansions or contractions of a few key pathways.

We next asked whether the glomeruli that contribute the most to anatomical variation among strains are associated with particular classes of olfactory receptors. Mosquito OSNs can be assigned to three largely non-overlapping categories based on the types of receptors and co-receptors expressed ^34,35^. Those that express ligand-specific ionotropic receptors (IRs) together with the co-receptor Ir8a are sensitive to organic acids, while those that express IRs alongside the co-receptor Ir76b (and Ir25a) primarily detect amines ^43–46^. OSNs that express odorant receptors (ORs) and the co-receptor ORco form a third group that detect a diverse array of chemicals including alcohols, aldehydes, esters, and ketones ^47–49^. We assigned all 45 glomeruli included in our study to one or more of these three groups based on published data (Table S1, File S1 and see Methods) ^34,35,41^. The only two glomeruli not assigned were MD1, which relies primarily on gustatory receptors to sense carbon dioxide (despite also expressing Ir76b), and PD6, which we hypothesize to be the target of OSNs that use a non-canonical receptor to sense ammonia ^35,50^.

The relative position of ORco+, Ir8a+, and Ir76b+ glomeruli along the continuum of PC1 loadings revealed a striking pattern. The ten glomeruli with the largest positive loadings (larger in specialists) were all ORco+ (Fig. 4A), and ORco glomeruli had significantly larger loadings than non-ORco glomeruli in general (two-sided Mann-Whitney, Holm-adjusted, p=0.033), and than Ir8a glomeruli in particular (Fig. 4B,C; p=0.016). The glomeruli with the largest negative loadings (smaller in specialists) included representatives from all three categories (Fig. 4A,B). However, Ir8a glomeruli were generally smaller than non-Ir8a glomeruli (p=0.016). In other words, a subset of ORco pathways have expanded substantially in specialists, perhaps at the expense of those associated with Ir8a.

### ORco+ pathways strengthen preference for humans in both specialist and generalist subspecies

The preferential expansion of ORco+ pathways in the human-specialist subspecies of *Ae. aegypti* suggests that ORco+ neurons may be particularly important for discrimination between humans and non-human animals. Previous work supports this idea: knock-out of *orco* in ORL, the same human-specialist laboratory strain included in this study, significantly reduced preference for humans in a two-port olfactometer assay ^51^. However, it remains unclear how ORco+ neurons contribute to the behavior of ancestral generalist mosquitoes. They may be broadly important for host discrimination, helping ancestral mosquitoes choose animals in the same way that they help specialist mosquitoes choose humans. Alternatively, ORco pathways may specifically bias females towards human odor, even in generalist strains, which are less likely to choose humans at baseline. To explore these hypotheses, we used CRISPR/Cas9 to generate a null mutation in the *orco* locus of the most animal-preferring strain used in our study (FCV; Fig. 4D, Fig. S5A–D) and verified loss of ORco protein via antibody staining (Fig. 4E).

We tested the host odor preference of wild-type and *orco*-mutant mosquitoes from both FCV and ORL strains using a two-choice assay with a human arm and guinea pig as odor sources (Fig. 4F; n=7–8 individual humans, one guinea pig). As expected, wild-type ORL females strongly preferred the human while wild-type FCV females preferred the guinea pig (Fig. 4G). In ORL, loss of *orco* caused a modest but significant reduction in human preference (Tukey-adjusted p=5.5 × 10^−3^; Fig. 4G), consistent with previous studies ^51^ albeit with smaller effect size (∼20% reduction in preference index). Strikingly, *orco* mutation in FCV also significantly reduced human preference (p=1.6 × 10^−4^, Fig. 4G). In many trials, nearly all *orco*-mutant FCV mosquitoes that responded in the assay chose guinea pig odor over human odor, displaying a preference for the guinea pig that rivalled that of wild type specialists for humans. The reduction in human preference also remained significant in both genetic backgrounds when reorganizing the data to treat each of the 7-8 human subjects included in the experiment as independent replicates (i.e. when computing subject-specific changes in preference; Fig. S5E).

We also examined overall response rates (Fig. 4H) and found that specialist mosquitoes showed higher engagement in the assay than generalists regardless of genotype (Tukey-adjusted post hoc tests, all p<10^−5^). This is again consistent with previous studies ^24,27^. Notably, *orco* mutation slightly increased response rates in FCV (Fig. 4H), suggesting that the reduction in human preference is at least partially driven by an increased likelihood of responding to guinea pig odor. However, this effect was not statistically significant (Tukey-adjusted p=0.12).

Taken together, these results indicate that the concerted activity of ORco+ olfactory pathways helps guide mosquitoes away from the guinea pig and towards humans in both ancestral and derived backgrounds, consistent with the hypothesis that a broad enhancement of *orco*-mediated signals may have been an important step in the evolution of human preference.

## Discussion

### Selective expansion of ORco+ glomeruli during human host specialization

*Ae*.*aegypti* mosquitoes evolved to specialize in biting humans approximately 3–5 thousand years ago (Fig. 1A–B). Here we find that this transition was accompanied by systematic changes in the relative size of antennal lobe glomeruli—the targets of individual olfactory sensory neuron (OSN) subtypes in the insect brain. Importantly, the changes were broadly distributed, affecting not just one or two key glomeruli, but involving approximately one third of those examined (Fig. 4A, Fig. S4C–D). Moreover, all ten of the largest size increases in human-preferring females involved glomeruli targeted by OSNs that express the olfactory co-receptor *orco* and thus ligand-specific receptors in the OR family (Fig. 4A–C, Fig. S4C–D). We cannot say for sure whether these changes causally affect behavior. However, the major axis of anatomical variation closely tracks the odor preference continuum across five behaviorally diverse strains (Fig. 2G). Moreover, the only two glomeruli previously linked to human odor preference (PM2 and V3) are both among those that are significantly larger in human specialists (Fig. 3C, Fig. 3A, 4A).

Mechanistically, evolutionary changes in glomerulus size often reflect underlying changes in the number of OSNs that target the given glomerulus ^5,17,20,52^, and we confirmed this relationship in one case. A stepwise increase in the size of the PM2 glomerulus across strains with increasing human preference was mirrored by a similar stepwise increase in the number of Or4 neurons on antennae (Fig. 3C–E). In the noni fruit specialist *D. sechellia*, such increased pooling from OSNs onto downstream projection neurons has been linked to reduced neural adaptation and more persistent odor tracking ^21^. We hypothesize similar effects in human specialist *Ae. aegypti*; expansion of key ORco+ OSN populations may help females track human odor plumes with more precision and persistence.

At first glance, the selective enhancement of OR-associated pathways in human specialist mosquitoes is consistent with the idea that OR neurons play a primary role in host discrimination (versus baseline attraction to vertebrates). This simple model came from early studies of *orco* mutant females, which retained strong attraction to human odor in an olfactometer but no longer strongly preferred it over guinea pig odor ^51^ (see also ORL data in Fig. 4G). We expected that *orco* loss would similarly reduce host bias in generalist mosquitoes, but instead found the opposite. Generalist females carrying an *orco* mutation were even more guinea pig-biased than their wild-type counterparts (Fig. 4G). These tests should be repeated with other species of non-human animals to determine whether the results are general. If so, it would suggest that OR/ORco+ neurons do not promote host discrimination per se, but rather are specifically important for recognizing and responding to human odor across strains.

### Olfactory evolution across different timescales

The story of human specialist *Ae. aegypti* is similar in many ways to that of *D. sechellia*. Both are dipteran insects that evolved from ecological generalists that exploit a wide variety of resources to narrow specialists that display a strong preference for a single resource or host species. However, *D. sechellia* has had approximately 250,000 years to adapt to noni fruit, while *Ae. aegypti* began adapting to humans just 3-5 thousand years ago (Fig. 5A) ^22–24^. This contrast provides a unique opportunity to compare olfactory evolution over different time scales.

**Figure 5.**
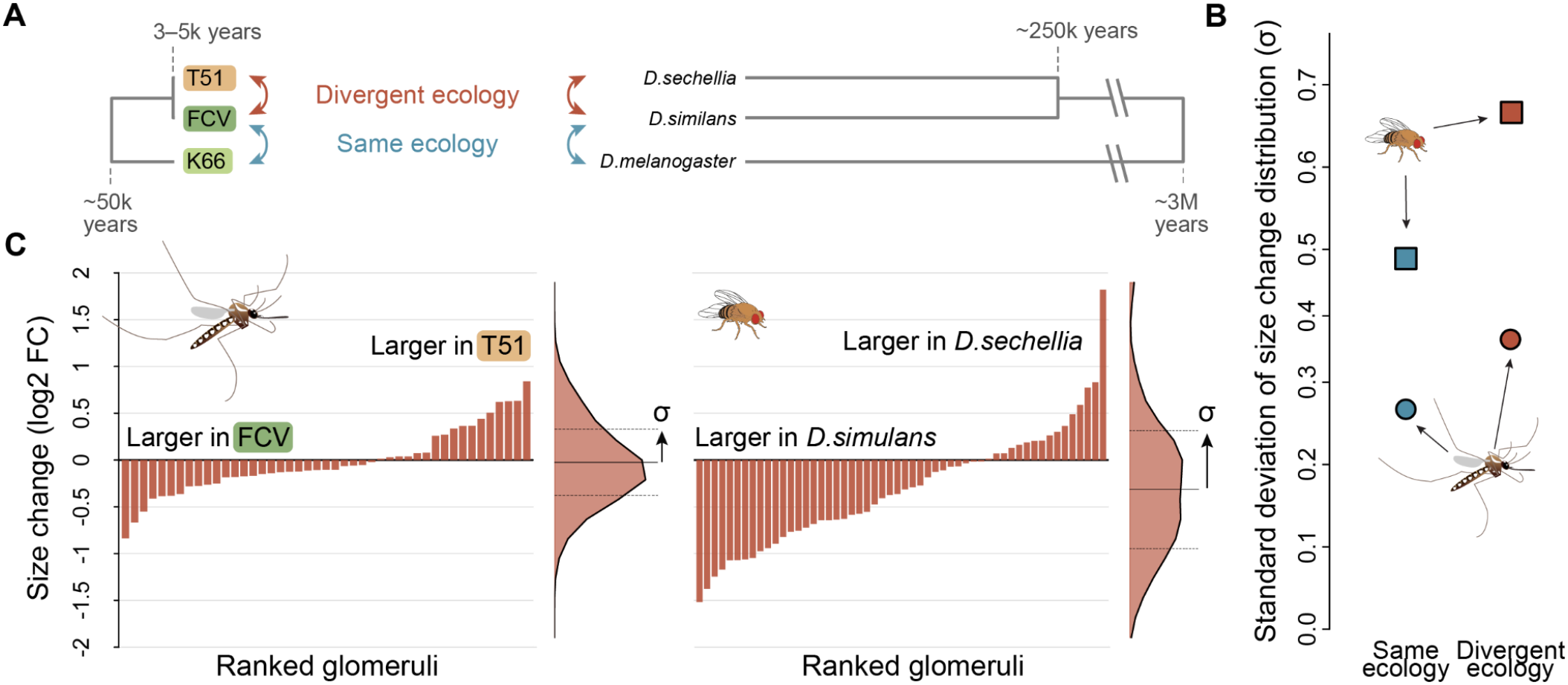
Olfactory evolution across different timescales. (A) Phylogenetic context for human specialization in *Ae. aegypti* (left) and noni fruit specialization in *D. sechellia* (right). Both systems feature an older split between generalist taxa and a more recent split between a specialist and its closest generalist relative. In *Ae. aegypti*, the older split separates generalist populations west and east of the Great Rift Valley, whereas human specialists arose from western generalists much more recently ^24,25,31^. (B) Standard deviations (σ) of ranked log_2_ fold-change distributions for comparisons between taxa with the same ecology or divergent ecology (see A). Circles represent *Ae. aegypti* comparisons; squares represent *Drosophila* comparisons. (C) Ranked log_2_ fold changes in mean relative glomerular volume for the divergent ecology comparisons. Positive values indicate larger relative volumes in the specialists; negative values indicate larger relative volumes in the generalists. Density plots to the right of each subpanel show the fold-change distributions, with vertical arrows indicating standard deviation (σ).

We replotted glomerulus size data from *Ae. aegypti* in a way that could also be applied to publicly available data from single strains of *D. sechellia* and closely related generalist species ^9^. More specifically, we selected one specialist strain (T51), the most closely related generalist strain (FCV), and a more distant generalist strain (K66). Note that there is a deep evolutionary split between generalist *Ae. aegypti* populations that currently reside west *versus* east of the Great Rift valley in Africa (dotted line in Fig. 2A), and human specialists evolved from western populations. This means that human specialists are more closely related to western generalists than either is to eastern generalists—a situation that mirrors the relationships among *D. sechellia, D. simulans*, and *D. melanogaster* (Fig. 5A). For both *Ae. aegypti* and *Drosophila*, we then compared glomerular size changes between the specialist and its closest generalist (‘divergent ecology’) and between the two generalists (‘same ecology’) (Fig. 5A, red and blue arrows).

Within mosquitoes and within *Drosophila*, glomeruli were more different between strains or species with divergent ecology than between those with the same ecology, resulting in log2 fold change distributions with larger standard deviations (Fig. 5B red *versus* blue). This was true despite the fact that the divergent-ecology comparisons involved much shorter evolutionary distances (Fig. 5A) and thus highlights the power of natural selection over drift to shape olfactory circuits. Nevertheless, it takes time for natural selection to act. If we consider just the divergent-ecology comparisons, the scale of remodeling was greater in the *Drosophila* specialist, which diverged from its closest generalist relative ∼250 thousand years, than in the mosquito specialist, which diverged ∼3-5 thousand years ago (Fig. 5A–B). More specifically, changes in glomerulus size were substantially larger in *D. sechellia*, with the most extreme changes reaching a log2 fold change +1.82 and −1.52, compared with +0.84 and −0.84 in human specialist *Ae. aegypti* (Fig. 5C).

We hypothesize that the more modest and distributed remodeling observed in *Ae. aegypti* represents an early stage of the same process that produced larger individual changes with more prominent outliers in *D. sechellia*. More specifically, the extent to which a trait can evolve across short timescales should be limited by the amount of genetic variation present in ancestors (preexisting or ‘standing’ variation). This is almost certainly true in *Ae. aegypti* as genome scans have failed to reveal any fixed genetic differences between subspecies; the variants that characterize specialist populations are also found at low frequency in generalists ^22,53,54^ and likely predate divergence. If selection remains stable for another several hundred thousand years, however, new mutations may provide the raw material necessary for more extreme change in the most important olfactory pathways.

Glomerular size (and corresponding OSN number) represents only one dimension of olfactory-circuit evolution. In *Drosophila*, specialization is also associated with changes in neuronal tuning, synaptic connectivity, and circuit function, which we did not examine here. It will be interesting to see whether similar patterns are observed across these other axes.

## Methods

### Mosquito strains

We used one lab strain (ORL) and four field-derived strains (T51, ZIK, K66, FCV) of *Aedes aegypti* in this study. Three field strains (T51, ZIK, FCV) were collected and established in a previous study from field-collected eggs ^24^. K66 was established from larvae and pupae collected in treeholes in the Kaya Bomu forest of the Rabai region of Kenya in 2017 (at the same time that the KBO strain studied by Rose et al., 2020 was established from eggs). Field strains were bred in the lab for a limited number of generations (2-6) before brain dissection, behavioral assays and brain stainings.

### Mosquito rearing and colony maintenance

All mosquitoes used in this research were reared at 26°C, 75% RH on a 14:10 light/dark cycle. Larvae were hatched in deoxygenated water and fed Tetramin Tropical Tablets (Pet Mountain, 16110M). Pupae were transferred to plastic bucket or bugdorm cages and provided access to 10% sucrose solution *ad libitum*. Females were allowed to blood-feed on a human arm prior to egg collection. Eggs were collected on wet filter papers (Whatman, 09-805B) for lab strains, or wet seed germination papers (Anchor Paper, SD5-1/4) for field strains. For ancestral generalist strains, potting soil (ACE Hardware) was dispersed on the papers to mimic natural oviposition environments. Eggs were dried for one week in the insectary before storage.

### Ethics and regulatory information

The use of live non-human animals in olfactometer trials was approved and monitored by the Princeton University Institutional Animal Care and Use Committee (protocol #1999 for live guinea pigs).

Human-blood feeding conducted for mosquito colony maintenance did not meet the definition of human subjects research, as determined by the Princeton University IRB (Non Human-Subjects Research Determination #6870).

### Olfactometer host-preference assays

For testing host preference in the five *Ae*.*aegypti* strains used in this study (Fig. 2B), we tested the host preference of mated, non-blood-fed, 7–11 day old female mosquitoes. The day before behavioral tests, females were sorted out into groups of 50-100 individuals in the cold room and housed overnight in the behavioral room with access to water only (no sucrose). We used a two-port olfactometer to test the host preference of female mosquitoes as previously described ^24,27^. One host chamber contained a human hand and arm up to the elbow, while the other chamber contained a guinea pig (*Cavia porcellus*). The human exhaled gently at the opening to the chamber once every 30 sec to provide a source of breath. We first acclimated 50–100 female mosquitoes in the olfactometer for 10 min, then opened a sliding door and activated a fan to pull air through the two host chambers and expose mosquitoes to host odor. Mosquitoes were able to fly upwind, sample the host-odor streams, and choose to enter either host port. After 10 min, we counted the number of mosquitoes trapped in each host port. The experiments in Fig. 2B involved two human subjects (East Asian male and caucasian female).

Wild-type and mutant behavioral assays (Fig. 4F–H) were conducted separately from the trials above using a modified protocol. Each trial included 23–50 females, 7–14 days post-eclosion. In addition to air drawn through the olfactometer by a fan, carbon-filtered, conditioned air from an independent building source was supplied to both ports through a snorkel. Human odor was provided by inserting a hand and forearm into the host port. Subjects also breathed gently through a nasal mask into the host chamber at the beginning and midpoint of each six-minute trial. Eight human volunteers were each tested with wild-type and mutant mosquitoes from both strains (Fig. S5E). Two mature, pigmented female guinea pigs were used as animal hosts.

### Immunostaining

*Brain staining*. As previously described ^34,55^, heads of 9–10 day old mated mosquitoes were first fixed in 4% paraformaldehyde (Electron Microscopy Sciences, 15713-S) for 3 hours at 4°C. Brains were dissected in PBS and blocked in normal goat serum (2%, Fisher Scientific, 005-000-121) for 2 days at 4°C. We then incubated brains in primary antibody solution for 2-3 days, followed by secondary antibody solution for another 2-3 days at 4°C. Brains were mounted in Vectashield (Vector, H-1000) with the ventral side facing the objective. Confocal stacks were taken with a 20X objective at XY resolution of 1024X1024 pixels and Z-step size of 1 µm (for antennal lobe) or 2 µm (for whole brain). Primary antibodies: mouse NC82 (1:50 dilution, DHSB, AB_2314866) and rabbit anti-GFP (1:10,000 dilution, ThermoFisher, A-11122). Secondary antibodies: goat-anti-mouse Alexa 488 (1:500 dilution, ThermoFisher, A-11029), goat-anti-rabbit Alexa 488 (1:500 dilution, ThermoFisher, A27034SAMPLE), and goat-anti-mouse CF680 (1:500 dilution, Biotium, 20065-1). Brains of the same strain were split into multiple tubes for staining, to minimize the confounding factor of staining artifacts in the same tube.

#### Antenna staining

We stained whole-mount mosquito antenna according to a recently published protocol ^34,56^. Heads of 7-10 day old mated females were first digested in HEPES buffer that contains chitinase (5 U/mL, Sigma-Aldrich, C6137-25UN) and chymotrypsin (100 U/mL, Sigma-Aldrich, CHY5S-10VL) at 37°C for 30-60 mins. For OR4-GFP stainings (Fig. 3D), we then fixed the heads in zinc-paraformaldehyde buffer (0.25% ZnCl_2_, 135mM NaCl, 1.2% sucrose, 0.03% Triton X-100, 2% paraformaldehyde) for 20-24 hours at room temperature. To better visualize neurons in the basal segments, we further bleached the heads in 10% H_2_O_2_ solution at 55°C for 45 mins. For ORco stainings (Fig. 4E), we fixed the heads in a paraformaldehyde buffer (4% PFA, 0.03% Triton X-100 in 1× PBS) for 24 hours on a rotator at 4°C and skipped the bleaching step. After several washing steps with PBST buffer at room temperature, we removed the antennae off with fine forceps, dehydrated in 80% methanol and 20% DMSO at room temperature for 1 hour, and blocked in normal goat serum solution (1X PBS, 1% DMSO, 5% normal goat serum, 0.03% Triton X-100) overnight at 4°C. We incubated antennae in primary antibody solution for 3-4 days, followed by secondary antibody solution for another 3-4 days at 4°C. Antennae were mounted in Vectashield (Vector, H-1000) for confocal imaging. We collected 4-5 volumes per antennae (1024X1024 pixels, z-step size 1µm) to cover the whole length with a 20X objective. Primary antibody for OR4-GFP stainings: rabbit anti-GFP (1:200 dilution, ThermoFisher, A-11122). Primary antibody for ORco-GFP stainings: rabbit anti-orco EC2 (1:50 dilution, courtesy of the Vosshall Lab) ^47^; Secondary antibodies: goat-anti-rabbit Alexa 555 (1:200 dilution, ThermoFisher, A-21428), goat-anti-rabbit Alexa 488 (1:200 dilution, ThermoFisher, A-11008).

### Glomerular tracing and reconstruction

#### Glomerular tracing

We first replaced sample names with random strings using custom *Python* codes before tracing, to mask the strain brain identity from tracers. Once the brain identity was revealed, further modification on the tracing was not allowed. We used the *TrakEM2* package ^57^ in *ImageJ* ^58^ to manually trace glomeruli in the antennal lobe (AL). Raw confocal stacks were imported into *TrakEM2* without any pre-processing. For a given brain, tracers randomly selected one AL (in the left or right hemisphere) for tracing. We traced 45 glomeruli in every AL according to a previously published atlas ^32^ in *Ae. aegypti*, excluding 5 small glomeruli (CD1-4 and PD7) that we couldn’t reliably identify across brains. Additionally, we ignored part of the ventral AL that was previously named Johnston’s organ center (JOC), since there is controversy on its role in olfaction or audition ^32–34,59^, and the glomerular boundaries are less clear compared to other regions in the AL. For a given AL, we started tracing with landmark glomeruli that were stereotyped across brains (italic in Fig. S1: V1, AM1, AM2, AL1, AD1, AD2, PM2, PM4, PC1, MD1, MD2, MD3, PD1, PD2, PD6, PC1, PL1, PL5, PL6), and then traced the remaining glomeruli based on their relative position to the landmarks glomeruli. For a given glomerulus, we first delineated its boundary in the z-stack that has the largest area and then traced it in adjacent upper and lower z-stacks until it was no longer distinguishable from the background. Two investigators contributed to glomerular segmentation. One investigator traced all brains, while a second investigator independently traced a subset of nine brains to assess inter-rater reproducibility. Corresponding glomerular volumes obtained by the two investigators were strongly correlated across these brains (Pearson’s r=0.965; Fig. S2G–I), indicating that volume measurements were highly consistent between tracers.

#### Volume calculation

The absolute volumes of glomeruli were calculated automatically within *TrakEM2*. Relative volumes were then calculated by dividing absolute glomerular volumes with the total volume of the 45 traced glomeruli. Total AL volumes were calculated as the sum of the 45 matched glomeruli within each individual AL and the whole brain volume used to normalize the AL volume was measured in Fiji-imageJ.

#### 3D visualization

Tracing was exported from *TrakEM2* as tiff stacks for further 3D rendering and analysis. We used the *Matlab* function *alphaShape* (Fig. S2A,B) or custom Python codes (Fig. 2C, 3A, 4B) to render the traced AL in 3D.

### Affine registration across brains

For the analyses presented in Fig. S2A–F, we used the Computational Morphometry Toolkit (CMTK, http://nitrc.org/projects/cmtk) to register AL tracings across different brains. For a given set of AL tracings, we chose one high-quality tracing as the initial reference template. Tracings of other ALs were registered to the template with affine transformations only (translation, rotation, scale, and shearing). Command line: ‘*munger -b {folder_bin} -a -r 01 -T 22 -l a -X 16 -C 4 -G 32 -R 3 -A ‘--exploration 16 --accuracy 0*.*8 --dofs 6,12 --class-ref label --class-flt label’ -2 ‘--nn’ -s {name_ref} images*’. Registration was done separately for specialist and generalist brains.

### Generation of Or4-T2A-mCD8:GFP transgenic line

#### CRISPR/Cas9 gene targeting in the ORL strain

We used CRISPR-mediated homologous recombination ^55,60^ to insert the membrane-bound fluorescent reporter mCD8:GFP into the endogenous *AaegOr4* (AAEL015147) locus of the *Ae. aegypti* genome. We designed an sgRNA targeting the second exon of *AaegOr4* (GGTGGAGATGATCTACGGTC<u>GGG</u>, PAM sequence underlined; Fig. S3A). We generated the double-stranded DNA template for the transcription of sgRNA via a template-free polymerase chain reaction (PCR) with partially overlapping primers (IDT) and purified the product with Ampure XP beads (Beckman Coulter, A63880). We then transcribed sgRNA in vitro using the MEGAscript T7 Transcription Kit (ThermoFisher Scientific, AM1334) with 37°C incubation for 16 hours, treated the product with DNAse at 37°C for 15 min, and purified with MEGAclear Transcription Clean-Up Kit (ThermoFisher Scientific, AM1908). We prepared the donor plasmid (Or4-T2A-mCD8:GFP-3XP3-dsRed, Addgene #219789) using the InFusion HD Kit (Clontech, 638910) and EndoFree Plasmid Maxi Kit (Qiagen, 12362), and verified it via Sanger sequencing. Embryos (n=2245) were split into two groups for injection: one group received the regular injection mix (sgRNA, donor plasmid and Cas9 protein), while for the other group we also included dsRNA that targeted the Ku70 gene to knock-down the non-homologous end joining (NHEJ) pathway and theoretically in order to enhance the homology-directed repair (HDR) efficiency ^61^. To make Ku70 dsRNA, we first extracted RNA from ORL mosquitoes using the RNeasy Mini Kit (Qiagen, 74104), then reverse-transcribed into cDNA library using the ThermoScript RT-PCR System (Life Technologies, 11146-024). We synthesized dsRNA using the MEGAscript RNAi Kit (Fisher Scientific, AM1626) and purified dsRNA using the MEGAclear Transcription Clean-Up Kit (ThermoFisher Scientific, AM1908). To make the mix for embryo injection, we first mixed the DNA or RNA components of the injection mix (donor plasmid, 500 ng/uL; sgRNA, 40 ng/uL; Ku70 dsRNA: 100 ng/uL), purified the mixture via ethanol precipitation, and resuspended in Ambion nuclease-free water (Life Technologies, AM9937), before adding recombinant Cas9 protein (300 ng/µL; PNA Bio, CP01-200). The mMix was injected into the ORL Orlando (ORL) strain at the Insect Transformation Facility at the University of Maryland Institute for BioScience & Biotechnology. Injected g0 embryos were reared and outcrossed to ORL. g1 offspring Positive progenies were screened for red eyes (based on the 3XP3-dsRed fluorescence in larval eyes and subsequently verified with Sanger sequencing. The line was outcrossed to ORL wildtypes for 7 generations before homozygosing (Fig. S3C).

##### Plasmids and primers

Plasmid backbone: psL1180, linearized with restriction enzymes Ascl (NEB, R0558S) and AsiSi (NEB, R0630S).

sgRNA template: forward 5’-GAAATTAATACGACTCACTATAGGTGGAGATGATCTACGGTCGTTTTAGAGCTAGAAA TAGC-3’, reverse 5’-AAAAGCACCGACTCGGTGCCACTTTTT CAAGTTGATAACGGACTAGCCTTATTTTAA CTTGCTATTTCTAGCTCTAAAAC-3’ Donor plasmid homology arms: left arm, forward 5’-gccggcgcgggcgcgCTGTAACTTTCCAGAACACCACATA-3’, reverse 5’-ccgatccaaggcgcgCGTAGATCATCTCCAC CACC-3’; right arm, forward 5’-caatgtatcttagcgGTCGGGTGGTTACCGGA G-3’, reverse 5’-atggcggccgcggcgCGTTTTGTGCGGCAGGTAATAGAG-3’ Ku70 primers, same as in (*13*): 5’-taatacgactcactatagggTTTCGCTGGGTGTCAACATTTATTCC-3’; 5’-ggaaaaaaaaaCTTGATTTTCTTCGCTACTGACTTGA-3’; 5’-taatacgactcactatagggCATGAGAAACAAGATCATCAG-3’; 5’-ggaaaaaaaGATCTTCGTCGGCTACCGTA CA-3’ Sanger sequencing verification: forward 5’-GGATGCGTACCGTGCAAAAA-3’, reverse 5’-TGCCAACAACGTGTATCTTTCG-3’.

#### Introgression into forest strains by backcrossing

To count the number of Or4 neurons in forest genetic backgrounds, we crossed the Or4-T2A-mCD8:GFP females to males of the ZIK and FCV strain (Fig. 3E, Fig. S3C). Hybrid females were further backcrossed to ZIK and FCV males for 6 generations. To preserve genetic diversity, we used about 100 individuals of each sex for each cross and sampled eggs from all females for hatching.

We used low-coverage, whole-genome shotgun sequencing to assess ancestry across each chromosome in the final introgression lines. A single hindleg from each of 50-100 females of each introgression strain as well as the ORL, ZIK, and FCV parental strains were separately pooled in epitubes (1 tube with 50-100 legs per strain) for Qiagen DNeasy extraction. The resulting genomic DNA was then used to generate Illumina DNA Prep libraries for NovaSeq 6000 sequencing. We targeted 20x coverage for parental strains and 10x coverage for the two introgression lines and mapped all reads to the AaegL5 genome ^62^. We then set out to identify SNPs fixed for alternative alleles between founder lines (ORL vs ZIK and ORL vs FCV) after masking annotated repeat regions ^62^. These ‘informative’ SNPs were further filtered for sites with >10x coverage in each founder. Finally, we estimated local ancestry in introgression lines by plotting the fraction of reads that contained ORL alleles at all informative SNPs within 1Mb bins (Fig. S3D–E).

### Generation of FCV orco knock-out lines

We used CRISPR/Cas9 mediated mutagenesis to generate two null mutant alleles of the *orco* locus in the generalist strain FCV (Fig. 4D–E; Fig. S5A–D) . We designed and ordered sgRNAs (IDT) targeting the fifth exon (TGGATCCGGCGGAAGCGACA<u>CGG</u>, PAM sequence underlined; Fig. S5A) and sixth exon (CGGTATCTACAACTCGAAAG<u>CGG</u>, Fig. S5B) of the endogenous *orco* locus, which corresponds to the beginning of the protein anchor domain ^63^. Protein truncation at either of these positions is expected to disrupt proper subunit assembly and insertion into the cell membrane (Fig. S5C,D). We mixed each sgRNA individually with Cas9 protein (IDT) for a final concentration of 120ng/ul sgRNA and 300 ng/ul Cas9, and sent the resulting mixes to the Insect Transformation Facility at the University of Maryland Institute for BioScience & Biotechnology for injection into approx. 250 FCV embryos each. We then crossed injected g0 insects to wild type FCV animals and screened g1 offspring for small frameshift mutations via PCR (exon 5: primer forward 5’-AGTTGACCATAGTGTACGGAAA-3’, primer reverse 5’-ATCTCGTTCGAATCGGCTCT-3’; exon 6: primer forward 5’-CGTAGTGAATGGAAGTGGCA-3’, primer reverse 5’-TGTTTTGCGTTTGGGAAGATG-3’) and Sanger sequencing. We isolated a 7 bp deletion at the exon 5 cut site (*orco*^7^ allele, Fig. 4D; Fig. S5A, C) and an independent 8 bp deletion at the exon 6 cutsite (*orco*^8^ allele, Fig. 4D; Fig. S5B, D). One line was established for each mutation from a single individual g1 founder female (*orco*^7^) or male (*orco*^8^). Both lines were outcrossed to wild type FCV for an additional 4 generations (for a total of 5 generations). During outcrosses, offspring carrying the mutation in each generation were identified by PCR product (*orco*^8^: primer forward 5’-CTTGAACGGTATCTACAGCGGA-3’, primer reverse 5’-CCACCCAGTACTTGATCGCA-3’) or restriction digest of the PCR product (*orco*^7^: primer forward 5’-AGTTGACCATAGTGTACGGAAA-3’, primer reverse 5’-ATCTCGTTCGAATCGGCTCT-3’; FastDigest BseLI, Thermo Scientific, FD1204). For restriction digest, 15ul of the PCR product was mixed with 10ul digestion mix, (0.3ul enzyme, 1ul CutSmart buffer, New England Biolabs, and 8.7ul nuclease freeNF water), incubated at 37°C for 180 minutes and then 20 min on 65°C to stop the digest. After outcrossing, we incrossed heterozygotes but were unable to obtain homozygous offspring for either line, suggesting that both mutations are linked to recessive deleterious alleles nearby on the same chromosome. We therefore crossed the two lines together and selected offspring carrying one copy of each mutation (heteroallelic mutants) to establish the final knock-out line (orco^7/8^).

### Comparative analysis of glomerular changes in *Aedes* and *Drosophila*

To compare the magnitude of antennal-lobe reallocation between *Ae. aegypti* and *Drosophila*, we used published species-averaged relative glomerular volumes (n=4-6 brains per species) for the *D. melanogaster–D. simulans–D. sechellia* clade ^**9**^ and strain-averaged relative volumes from the present study. For each glomerulus, we calculated log_2_ fold changes for four comparisons: *D. sechellia/D. simulans* and T51/FCV, representing divergent ecologies, and *D. simulans/D. melanogaster* and FCV/K66, representing similar ecologies (Fig. 5A). T51 was selected to represent human specialists because, like FCV and K66, it is field-derived, whereas ORL has been in the laboratory for many more generations. Within each comparison, glomerular fold changes were rank-ordered from the largest decrease to the largest increase for visualization (Fig. 5B), independent of glomerular identity. The overall magnitude of reallocation was quantified as the standard deviation of log_2_ fold changes across glomeruli (Fig. 5C). We also used a second published *Drosophila* dataset for a similar comparison ^**64**^ and got comparable results that are not reported here.

### Quantification and Statistical Analysis

#### Statistical modeling of olfactometer results (Fig. 2B,4G–H)

We analyzed the numbers of mosquitoes choosing the human and guinea-pig odor ports using beta-binomial generalized linear mixed models implemented in the R package *glmmTMB* ^65^. The models estimated the probability of choosing the human host, conditional on choosing either host, while accommodating overdispersion among trials. Strain (Fig. 2B) or strain–genotype group (Fig. 4G) was included as a fixed effect, and experimental day and human subject were included as random intercepts. The overall effect of strain or strain–genotype group was evaluated using a likelihood-ratio test comparing the full model with a reduced model containing only the random effects. Model-estimated human-choice probabilities and 95% confidence intervals were obtained using *emmeans* ^66^. For visualization, estimated probabilities were transformed into a preference index (PI = 2p-1). The R function *cld* was used for pairwise comparison of least-square means underlying the letter groupings and generating letter display of grouping and pairwise comparisons of estimated marginal means were performed with Tukey adjustment for multiple comparisons. For mutant experiments, overall response rate was analyzed separately using an analogous beta-binomial generalized linear mixed model (Fig. 4H). Mosquitoes choosing either odor port were classified as responders, whereas mosquitoes making no choice were classified as nonresponders. Fixed and random effects were identical to those used in the corresponding preference model.

#### Paired reduction in Preference Index for orco mutants (Fig. S5E)

We restricted the preference data to trials in which wild-type and *orco* mutant mosquitoes of the same strain (ORL or FCV) were tested with the same human subject on the same day. If a human subject was used multiple times on the same day with the same strain and genotype, their preference index was averaged. We then calculated the difference in preference (ΔPI) for each day-matched pair, as PI^mutant^ − PI^wild-type^ for both strains separately. We finally averaged ΔPI for the same subject across days, if applicable. Negative values indicate that mutants were more animal-preferring that wild type. Within-strain changes were assessed using two-sided Wilcoxon signed-rank tests against zero, including all available subjects (FCV, n = 7; ORL, n = 8; asterisks in Fig. S5E). P-values for the two within-strain tests were Holm-adjusted. Significance was assessed at α = 0.05.

#### Principal component analysis (PCA) of relative glomerular volumes (Fig. 2E–G, S2K–L)

We conducted PCA on the relative volumes of 45 glomeruli from all 38 brains with the *R* function *prcomp*. We set the ‘center’ and ‘scale’ parameter to be true, to standardize the relative volume of each glomerulus.

#### Identification of glomeruli with significant size changes between subspecies (Fig. 3B–C, S4A–B)

For each of the 45 glomeruli, relative-volume measurements from individual specialist brains (ORL, T51) and generalist brains (FCV, ZIK, K66) were compared using a two-sided Wilcoxon rank-sum test. The resulting p-values were corrected across glomeruli using the Benjamini–Hochberg false-discovery-rate procedure, with an adjusted p<0.05 considered significant (filled circles in Fig. S4C-D). Effect size and direction were quantified for each glomerulus as the log_2_ ratio of mean relative volume across pooled specialist brains to that across pooled generalist brains (Fig. S4C–D). Positive values indicated larger relative volumes in specialists, whereas negative values indicated smaller relative volumes.

#### Co-receptor-class assignment and PC1 loading distributions (Fig. 4A–C, S4C–D, Table S1)

We assigned glomeruli to co-receptor classes by comparing our tracings with confocal antennal-lobe image stacks from previous studies in which Ir8a-, Ir76b-, and/or Orco-expressing neurons were labeled with GFP ^34,41^. Two investigators independently matched corresponding glomeruli across datasets and resolved disagreements by consensus. Several glomeruli received input from neurons expressing more than one co-receptor. This is consistent with single-nucleus RNA sequencing data ^34,35^. However, snRNAseq data also tells us that in nearly all such cases, the ligand-specific receptors present in the given cell type are associated with only one of the coexpressed co-receptors ^35^. For example, *orco, Ir8a*, and *Ir76b* are co-expressed in two antennal cell types, but those cell types do not express any ligand-specific IRs that could form a complex with Ir8a or Ir76b. Instead, they express one or more ligand-specific ORs. We therefore assigned ORco as the sole ‘functional’ coreceptor for the corresponding glomeruli. Likewise, *orco* and *Ir76b* are coexpressed in the neurons that innervate two palp glomeruli, MD2 and MD3. These cell types each express one ligand-specific OR at very high levels. They also express several ligand-specific IRs, but at much lower levels. We therefore assigned ORco as the primary co-receptor for these glomeruli. One antennal cell type expresses both orco and Ir76b without Ir8a. This cell type expresses high levels of both ligand-specific ORs and ligand-specific IRs. The corresponding glomerulus was therefore assigned to both ORco and Ir76b. Expression and final class assignments for all glomeruli are provided in Table S1. To test whether contributions to the major axis of variation in the PCA differed by coreceptor class, we compared PC1 loadings among Orco+, Ir8a+, and Ir76b+ glomeruli using two-sided Mann–Whitney U tests. Glomeruli expressing neither of the three coreceptors and the glomerulus assigned two functional coreceptors were excluded from this analysis. We performed three pairwise comparisons between classes and three comparisons of each class against the remaining two classes combined. P-values were Holm-adjusted across all six comparisons.

## Supporting information

File S1 interactive AL atlas

## Resource availability

### Lead contact

Requests for further information and resources should be directed to and will be fulfilled by the lead contact, Carolyn S. McBride.

### Materials availability

Transgenic strains and other materials are available upon request.

### Data and code availability

Source data tables and code used for statistical analyses and figure generation are available on GitHub (https://github.com/mcbridelab/Weiss_Zhao_2026_AaegAntennalLobeEvolution). Raw confocal imaging data and TrakEM2 tracing files are available from the lead author upon request.

## Acknowledgments

We thank members of the McBride lab for discussion and comments on the manuscript; Margo Herre, Meg Younger, Benjamin Matthews, Stephan Thiberge for advice on brain staining and peripheral tissue imaging; Rob Harrell for mosquito embryo injections; Alexis Kriete, Azwad Iqbal for help with mosquito breeding; Noah Rose for statistical advice and for calculating percent ancestry in sliding windows across the genomes of the introgression lines; and Pria Louka for help with brain staining. This work was funded in part by the National Institutes of Health via grants from NIDCD (R00DC012069) and NIAID (DP2AI144246) to C.S.M, as well as a Pew Scholar Award, Searle Scholar Award, Klingenstein-Simons Fellowship, Rosalind Franklin New Investigator Award, and the New York Stem Cell Foundation – Robertson Investigator Award. L.W. was supported by a C.V. Starr fellowship from the Princeton Neuroscience Institute.

## Author contributions

Conceptualization, L.W., Z.Z., and C.S.M.; Data curation, L.W., Z.Z.; Formal analysis, L.W., Z.Z.; Funding acquisition, L.C.M.; Investigation, L.W., D.T., M.M.W., A.S., S.E.M., Z.Z., C.S.M; Methodology, L.W., D.T., M.M.W., A.S., S.E.M., Z.Z., C.S.M; Project administration, L.W., Z.Z., and C.S.M.; Visualization, L.W., Z.Z.; writing – original draft, L.W., Z.Z., and C.S.M.; writing – review and editing, L.W., Z.Z., and C.S.M.

## Declaration of interests

The authors declare no competing interests.

### Declaration of generative AI and AI-assisted technologies in the manuscript preparation process

During the preparation of this work, the author(s) used ChatGPT and Claude in order to help with data analysis and to correct writing flow. After using this tool/service, the authors reviewed and edited the content as needed and take full responsibility for the content of the published article.

## Supplemental Material

Figures S1–S5 and Table S1.

File S1 (interactive glomerular atlas).

## Supplemental Material

**Figure S1.**
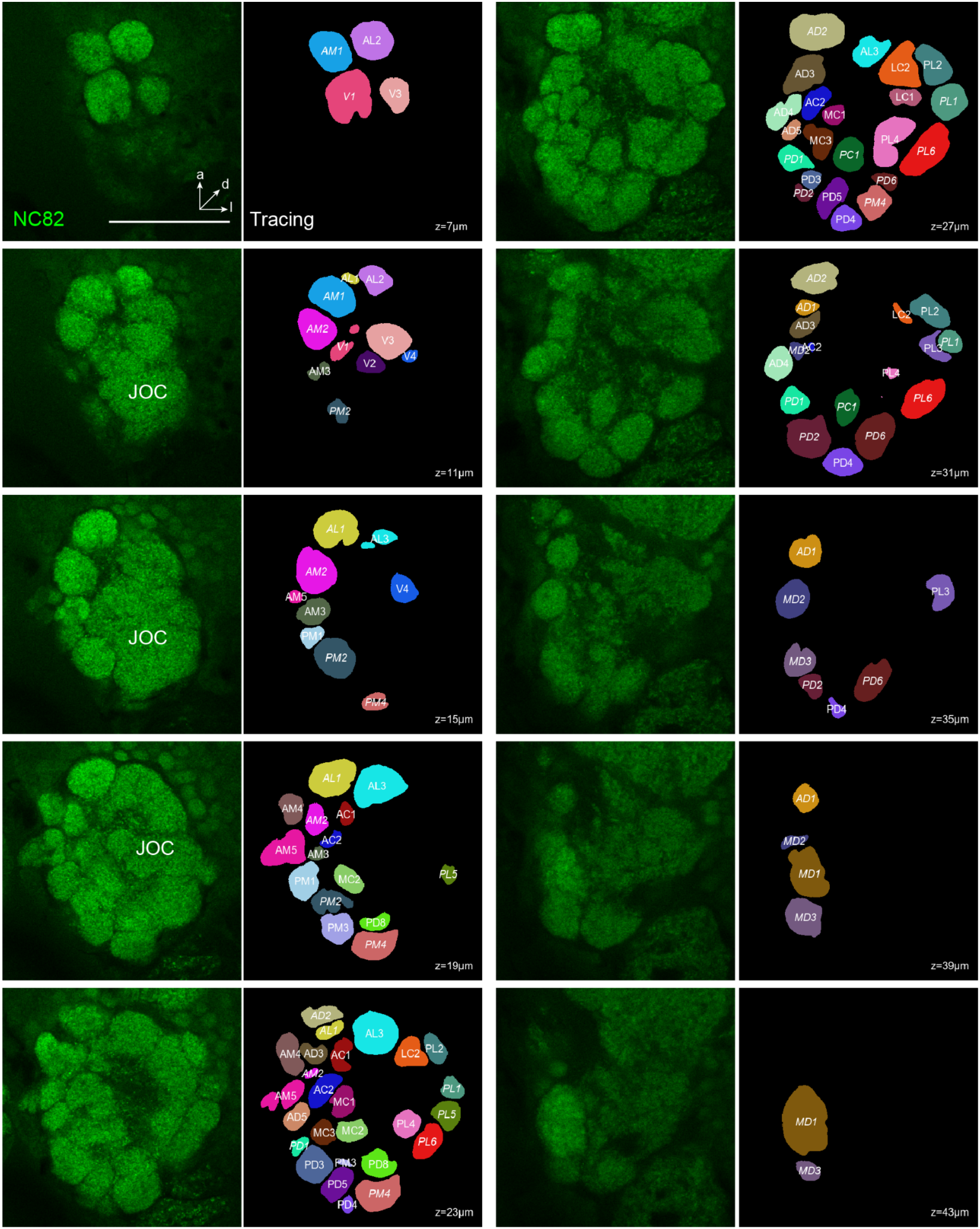
Confocal sections and corresponding glomerular tracings of an *Aedes aegypti* Orlando (ORL) female antennal lobe. Serial optical sections stained for neuropil (nc82, green) are shown alongside corresponding tracings, with individual glomeruli colored and labeled. Glomeruli labeled in italics denote landmark glomeruli (see Methods). Sections are displayed at 4-μm intervals from z = 7 to 43 µm. JOC, Johnston’s organ center; a, anterior; d, dorsal; l, lateral. Scale bar = 50µm. See File S1 in the Supplemental Material for the interactive atlas.

**Figure S2.**
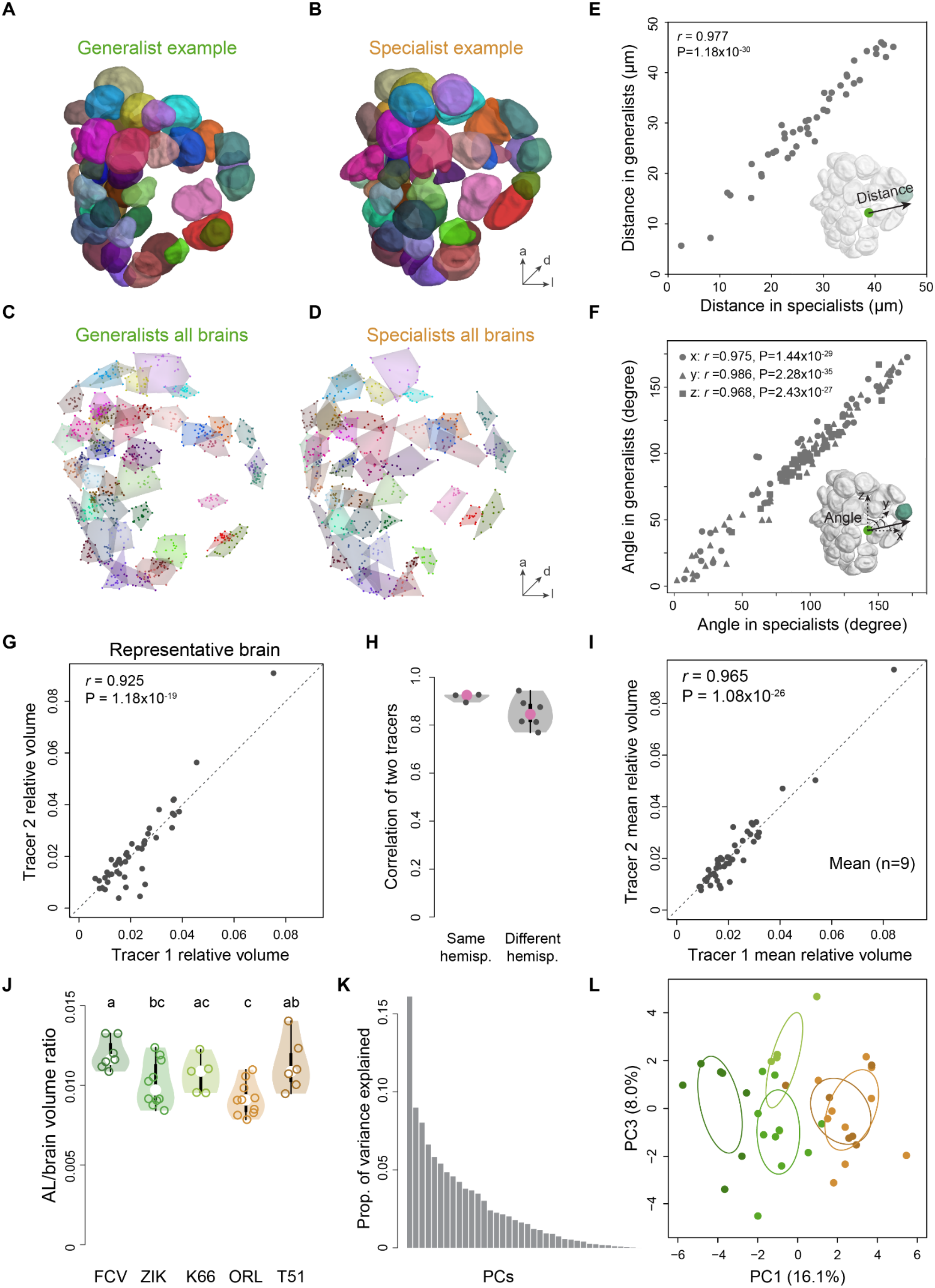
Glomerular organization, tracing validation, and antennal lobe volume across strains. (A–B) Three-dimensional glomerular volume reconstructions of representative generalist (A) and specialist (B) antennal lobes, with individual glomeruli shown in different colors. (C–D) Glomerular positions across all generalist (C) and specialist (D) brains after registration and alignment (see Methods). Each point represents the centroid of one glomerulus in one brain. Matching colors identify corresponding glomeruli, and polygons delineate their convex hulls. (E) Average distance of each glomerulus from the AL center in specialists *versus* generalists. (F) Average angular position of each glomerulus from the AL center along the x, y, and z axes in specialists *versus* generalists. (G–I) Agreement between the glomerulus volume data derived from tracings conducted by two people on the same 9 brains. (G) Glomerulus volumes from a single example brain. (H) Distribution of Pearson correlation coefficients for each brain (correlation of volumes across glomeruli), categorized by whether the two people traced ALs in the same hemisphere (i.e. the exact same AL, n=3 brains) or different hemispheres (n=6 brains). Gray and purple dots indicate individual brains and medians, respectively. (I) Mean relative volume of each glomerulus (n=45) across all nine brains. Dotted lines in (G, I) indicate equality; Pearson correlation coefficients and p values are shown. (J) Antennal lobe-to-brain volume ratios across five strains. Violin plots show distributions, with medians and interquartile ranges indicated. Points represent individual brains. Different letters indicate significant differences between strains (one-way ANOVA followed by Tukey-adjusted pairwise comparisons, *p*<0.05). (K) Proportion of variance explained by each principal component in the analysis of relative glomerular volumes. (L) Brain scores along PC1 and PC3, colored by strain; each point represents one individual brain; ellipses indicate one-standard-deviation covariance contours around each strain’s centroid.

**Figure S3.**
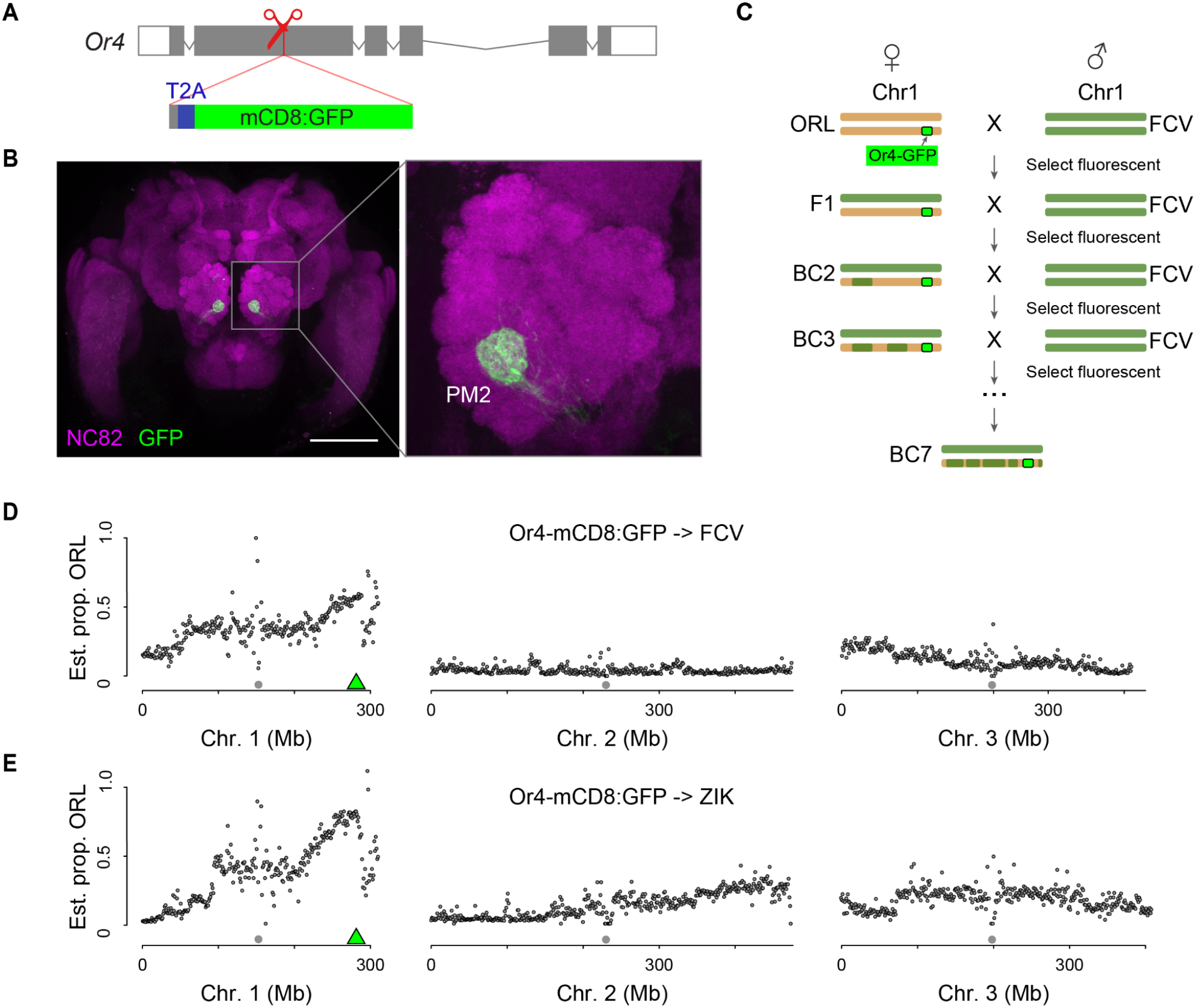
*Or4-T2A-mCD8:GFP* reporter line in ORL and introgression into the FCV and ZIK backgrounds. (A) Schematic of the *Or4* locus, CRISPR/Cas9 cut site, and T2A-mCD8:GFP insert. (B) Confocal images of the brain of an *Or4-T2A-mD8:GFP* female (left) and the right antennal lobe at higher magnification (right), stained for neuropil (nc82, magenta) and GFP (green). Scale bar, 100 μm (C) Crossing scheme for introgression of the reporter construct from ORL into FCV. The same was done with ZIK (not shown). (D–E) Estimated ORL ancestry in 1Mb windows across the genomes of the FCV (D) and ZIK (E) introgression lines estimated using low-coverage whole-genome shotgun sequencing. Plots show the fraction of reads in each 1Mb window that carry ORL alleles at ancestry-informative SNPs (see Methods). Both introgression lines retain predominantly recipient-strain ancestry on chromosomes 2 and 3, but show mixed ancestry across the centromere and distal arm of chromosome 1, where *Or4* is located (green triangle). Gray dots mark centromeres.

**Figure S4.**
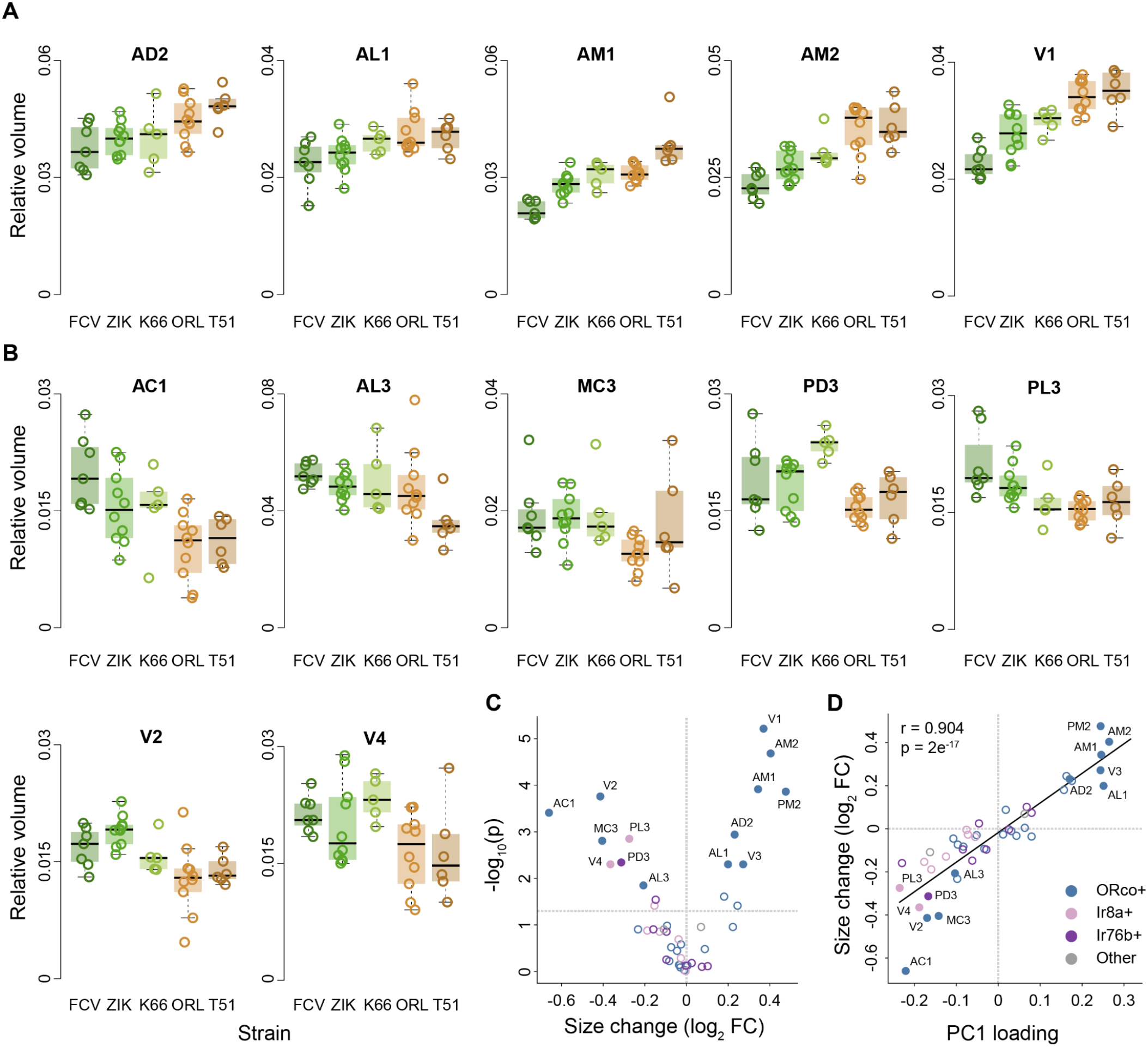
Glomeruli with significant volume differences between generalist and specialist strains. (A–B) Relative volumes across all five strains for glomeruli significantly larger in specialists (A; see also V3 and PM2 in Fig. 3C) or generalists (B). Each circle represents one glomerulus in an individual female brain; medians and interquartile ranges are shown. (C) Glomerular volume changes between specialist and generalist strains, plotted as the log_2_ fold change in mean relative volume (specialist/generalist) against −log_10_(p) from two-sided Wilcoxon rank-sum tests (see Methods). The vertical line marks no volume change; the dotted horizontal line marks unadjusted p=0.05. (D) Relationship between PC1 loadings and log_2_ fold changes from (C). The black line shows the linear fit (Pearson’s r=0.904, p=2×10^-17^). Each point in (C–D) represents one glomerulus. Filled symbols indicate significant differences after Benjamini–Hochberg correction (BH-adjusted p<0.05); significant glomeruli are labeled. Colors indicate co-receptor class.

**Figure S5.**
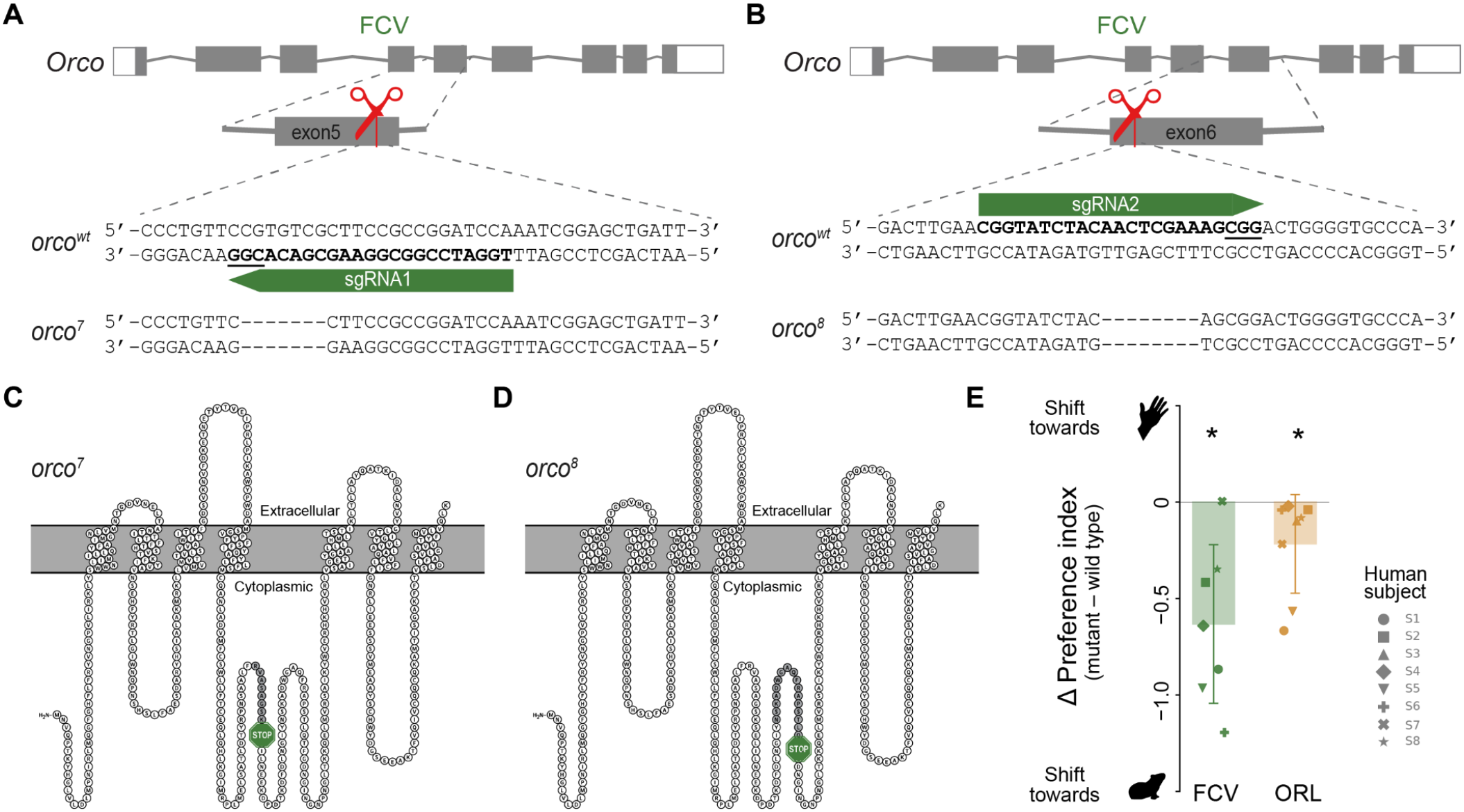
Generation of *orco* null alleles in the FCV genetic background. (A–B) Gene schematics and DNA sequences showing CRISPR/Cas9-generated deletions of 7 bp in exon 5 (*orco7*; A) and 8 bp in exon 6 (*orco8*; B). (C–D) Predicted ORco amino acid sequences and protein snake plots showing frameshifts and premature stop codons in *orco7* (C) and *orco8* (D). (E) Human subject-specific changes in preference index between wild-type and *orco* mutant mosquitoes in the ORL and FCV backgrounds (PI^mut^ − PI^wt^). Symbols identify individual subjects; bars show means ± SD. Asterisks indicate significant differences from zero within each strain (two-sided Wilcoxon signed-rank tests with Holm correction; FCV, n=7; ORL, n=8; *adjusted p<0.05).

**Table S1.** Assignment of each glomerulus to a primary functional co-receptor. Glomerular IDs in this study follow Ignell et al. (2005). Co-receptor expression patterns were determined by careful inspection of confocal images from Herre et al. 2022 (Ir8a>CD8:GFP and Ir76b>CD8:GFP) and Zhao et al. 2022 (ORco-QF2-QUAS-GCaMP6f) ^1,2^. Six glomeruli were labelled by more than one of the three focal co-receptors. In these cases, one or two ‘functional’ co-receptors were then assigned based on the type of ligand-specific receptor(s) found in the same neurons, inferred from single-nucleus RNA sequencing data^3^ (see Methods). The last column lists PC1 loadings as presented in Figure 4A. See File S1 in the Supplemental Material for the interactive atlas.

| **Glomerulus ID (Ignell 2005 & this study)** | **Expressed co-receptor(s)** | **Primary functional co-receptor(s)** |  | **PC1 loading** |
|---|---|---|---|---|
| AC1 | Orco | Orco |  | -0.22069 |
| AC2 | Orco | Orco |  | 0.162802 |
| AD1 | Orco + Ir76b | Orco | Ir76b | 0.079497 |
| AD2 | Orco | Orco |  | 0.170453 |
| AD3 | Orco | Orco |  | -0.09781 |
| AD4 | Orco | Orco |  | -0.08323 |
| AD5 | Orco | Orco |  | -0.03329 |
| AL1 | Orco | Orco |  | 0.251342 |
| AL2 | Orco | Orco |  | 0.156829 |
| AL3 | Orco | Orco |  | -0.10316 |
| AM1 | Orco | Orco |  | 0.2458 |
| AM2 | Orco | Orco |  | 0.264648 |
| AM3 | Orco | Orco |  | 0.175827 |
| AM4 | Orco | Orco |  | -0.05155 |
| AM5 | Orco | Orco |  | 0.043447 |
| LC1 | Ir8a | Ir8a |  | -0.15974 |
| LC2 | Ir8a | Ir8a |  | -0.05484 |
| MC1 | Orco | Orco |  | 0.063374 |
| MC2 | Orco + Ir76b + Ir8a | Orco |  | 0.018092 |
| MC3 | Orco + Ir76b + Ir8a | Orco |  | -0.14215 |
| MD1 | - | - |  | 0.062901 |
| MD2 | Orco + Ir76b | Orco |  | -0.09649 |
| MD3 | Orco + Ir76b | Orco |  | -0.10704 |
| PC1 | Ir76b | Ir76b |  | -0.22959 |
| PD1 | Orco | Orco |  | 0.011628 |
| PD2 | Ir76b | Ir76b |  | -0.08431 |
| PD3 | Ir76b | Ir76b |  | -0.16687 |
| PD4 | Ir76b | Ir76b |  | -0.02839 |
| PD5 | Ir76b | Ir76b |  | 0.025661 |
| PD6 | - | - |  | -0.16266 |
| PD8 | Ir76b | Ir76b |  | 0.079657 |
| PL1 | Ir8a | Ir8a |  | -0.07573 |
| PL2 | Ir8a | Ir8a |  | -0.07226 |
| PL3 | Ir8a | Ir8a |  | -0.23513 |
| PL4 | Ir8a | Ir8a |  | -0.12457 |
| PL5 | Ir8a | Ir8a |  | -0.17662 |
| PL6 | Ir76b + Ir8a | Ir76b |  | -0.04583 |
| PM1 | Orco | Orco |  | 0.030955 |
| PM2 | Orco | Orco |  | 0.244323 |
| PM3 | Ir76b | Ir76b |  | -0.06187 |
| PM4 | Ir76b | Ir76b |  | 0.067849 |
| V1 | Orco | Orco |  | 0.315753 |
| V2 | Orco | Orco |  | -0.16968 |
| V3 | Orco | Orco |  | 0.243989 |
| V4 | Ir8a | Ir8a |  | -0.1883 |

## References

1. Newcomb, J. M., Sakurai, A., Lillvis, J. L., Gunaratne, C. A. & Katz, P. S. Homology and homoplasy of swimming behaviors and neural circuits in the Nudipleura (Mollusca, Gastropoda, Opisthobranchia). Proceedings of the National Academy of Sciences 109, 10669–10676 (2012).

2. Hong, R. L. et al. Evolution of neuronal anatomy and circuitry in two highly divergent nematode species. eLife 8, e47155 (2019).

3. Tosches, M. A. From Cell Types to an Integrated Understanding of Brain Evolution: The Case of the Cerebral Cortex. Annu. Rev. Cell Dev. Biol. 37, 495–517 (2021).

4. Leary, G. P. et al. Single mutation to a sex pheromone receptor provides adaptive specificity between closely related moth species. Proceedings of the National Academy of Sciences 109, 14081–14086 (2012).

5. Linz, J. et al. Host plant-driven sensory specialization in Drosophila erecta. Proc Biol Sci 280, 20130626 (2013).

6. Yan, X. et al. Glomerular Organization of the Antennal Lobes of the Diamondback Moth, Plutella xylostella L. Front. Neuroanat. 13, (2019).

7. Baier, F. et al. The neural basis of species-specific defensive behaviour in Peromyscus mice. Nature 645, 439–447 (2025).

8. Auer, T. O., Shahandeh, M. P. & Benton, R. Drosophila sechellia : A Genetic Model for Behavioral Evolution and Neuroecology. Annu. Rev. Genet. 55, 527–554 (2021).

9. Depetris-Chauvin, A. et al. Evolution at multiple processing levels underlies odor-guided behavior in the genus Drosophila. Current Biology 33, 4771–4785.e7 (2023).

10. Carey, A. F. & Carlson, J. R. Insect olfaction from model systems to disease control. Proc Natl Acad Sci U S A 108, 12987–12995 (2011).

11. Vosshall, L. B., Amrein, H., Morozov, P. S., Rzhetsky, A. & Axel, R. A spatial map of olfactory receptor expression in the Drosophila antenna. Cell 96, 725–736 (1999).

12. Vosshall, L. B., Wong, A. M. & Axel, R. An olfactory sensory map in the fly brain. Cell 102, 147–159 (2000).

13. Gao, Q., Yuan, B. & Chess, A. Convergent projections of Drosophila olfactory neurons to specific glomeruli in the antennal lobe. Nat Neurosci 3, 780–785 (2000).

14. Stensmyr, M. C., Dekker, T. & Hansson, B. S. Evolution of the olfactory code in the Drosophila melanogaster subgroup. Proceedings of the Royal Society B: Biological Sciences https://doi.org/10.1098/rspb.2003.2512 (2003) doi:10.1098/rspb.2003.2512.

15. Zhao, Z. & McBride, C. S. Evolution of olfactory circuits in insects. Journal of Comparative Physiology A 206, 353–367 (2020).

16. Keesey, I. W. et al. Functional olfactory evolution in Drosophila suzukii and the subgenus Sophophora. iScience 25, 104212 (2022).

17. Dekker, T., Ibba, I., Siju, K. P., Stensmyr, M. C. & Hansson, B. S. Olfactory Shifts Parallel Superspecialism for Toxic Fruit in Drosophila melanogaster Sibling, D. sechellia. Current Biology 16, 101–109 (2006).

18. Prieto-Godino, L. L. et al. Evolution of Acid-Sensing Olfactory Circuits in Drosophilids. Neuron 93, 661–676.e6 (2017).

19. Prieto-Godino, L. L., Schmidt, H. R. & Benton, R. Molecular reconstruction of recurrent evolutionary switching in olfactory receptor specificity. eLife 10, e69732 (2021).

20. Auer, T. O. et al. Olfactory receptor and circuit evolution promote host specialization. Nature 579, 402–408 (2020).

21. Takagi, S. et al. Olfactory sensory neuron population expansions influence projection neuron adaptation and enhance odour tracking. Nat Commun 15, 7041 (2024).

22. Crawford, J. E. et al. Population genomics reveals that an anthropophilic population of Aedes aegypti mosquitoes in West Africa recently gave rise to American and Asian populations of this major disease vector. BMC Biol 15, 16 (2017).

23. Powell, J. R., Gloria-Soria, A. & Kotsakiozi, P. Recent history of Aedes aegypti: Vector genomics and epidemiology records. BioScience 68, 854–860 (2018).

24. Rose, N. H. et al. Climate and Urbanization Drive Mosquito Preference for Humans. Curr Biol 30, 3570–3579.e6 (2020).

25. Rose, N. H. et al. Dating the origin and spread of specialization on human hosts in Aedes aegypti mosquitoes. eLife 12, e83524 (2023).

26. Gouck, H. K. Host preferences of various strains of Aedes aegypti and A. simpsoni as determined by an olfactometer. Bulletin of the World Health Organization 47, 680–683 (1972).

27. McBride, C. S. et al. Evolution of mosquito preference for humans linked to an odorant receptor. Nature 515, 222–227 (2014).

28. Zhao, Z. et al. Anterior forebrain pathway in parrots is necessary for producing learned vocalizations with individual signatures. Curr Biol 33, 5415–5426.e4 (2023).

29. Yang, K., Huang, L.-Q., Ning, C. & Wang, C.-Z. Two single-point mutations shift the ligand selectivity of a pheromone receptor between two closely related moth species. eLife 6, e29100 (2017).

30. Bendesky, A. et al. The genetic basis of parental care evolution in monogamous mice. Nature 544, 434–439 (2017).

31. Gloria-Soria, A., Soghigian, J., Kellner, D. & Powell, J. R. Genetic diversity of laboratory strains and implications for research: The case of Aedes aegypti. PLoS Negl Trop Dis 13, e0007930 (2019).

32. Ignell, R., Dekker, T., Ghaninia, M. & Hansson, B. S. Neuronal architecture of the mosquito deutocerebrum. Journal of Comparative Neurology 493, 207–240 (2005).

33. Shankar, S. & McMeniman, C. J. An updated antennal lobe atlas for the yellow fever mosquito Aedes aegypti. PLoS Negl Trop Dis 14, e0008729 (2020).

34. Herre, M. et al. Non-canonical odor coding in the mosquito. Cell 185, 3104–3123.e28 (2022).

35. David, E. et al. Odorant receptor coexpression and multi-expression in the dengue mosquito. Nat Commun 17, 9828 (2026).

36. McMeniman, C. J., Corfas, R. A., Matthews, B. J., Ritchie, S. A. & Vosshall, L. B. Multimodal Integration of Carbon Dioxide and Other Sensory Cues Drives Mosquito Attraction to Humans. Cell 156, 1060–1071 (2014).

37. Majeed, S., Hill, S. R., Birgersson, G. & Ignell, R. Detection and perception of generic host volatiles by mosquitoes modulate host preference: context dependence of (R)-1-octen-3-ol. Royal Society Open Science 3, 160467 (2016).

38. Frunze, O., Lee, D., Lee, S. & Kwon, H. W. A single mutation in the mosquito (Aedes aegypti) olfactory receptor 8 causes loss of function to 1-octen-3-ol. Insect Biochemistry and Molecular Biology 104069 (2024) doi:10.1016/j.ibmb.2023.104069.

39. Vainer, Y. et al. Sensory coding of borneol repellency in culicine mosquitoes via the Or49 pathway. Nat Commun 17, 2981 (2026).

40. Cook, J. I. et al. Enantiomeric selectivity in behavioural and electrophysiological responses of Aedes aegypti and Culex quinquefasciatus mosquitoes. Bulletin of Entomological Research 101, 541–550 (2011).

41. Zhao, Z. et al. Mosquito brains encode unique features of human odour to drive host seeking. Nature 605, 706–712 (2022).

42. Zung, J. L., Kotb, S. M. & McBride, C. S. Exploring natural odour landscapes: A case study with implications for human-biting insects. eLife 12, (2023).

43. Abuin, L. et al. Functional Architecture of Olfactory Ionotropic Glutamate Receptors. Neuron 69, 44–60 (2011).

44. Raji, J. I. et al. Aedes aegypti Mosquitoes Detect Acidic Volatiles Found in Human Odor Using the IR8a Pathway. Current Biology 29, 1253–1262.e7 (2019).

45. Vulpe, A. & Menuz, K. Ir76b is a Co-receptor for Amine Responses in Drosophila Olfactory Neurons. Front. Cell. Neurosci. 15, (2021).

46. Ye, Z. et al. Discrete roles of Ir76b ionotropic coreceptor impact olfaction, blood feeding, and mating in the malaria vector mosquito Anopheles coluzzii. Proc. Natl. Acad. Sci. U.S.A. 119, e2112385119 (2022).

47. Larsson, M. C. et al. Or83b encodes a broadly expressed odorant receptor essential for Drosophila olfaction. Neuron 43, 703–714 (2004).

48. Benton, R., Sachse, S., Michnick, S. W. & Vosshall, L. B. Atypical Membrane Topology and Heteromeric Function of Drosophila Odorant Receptors In Vivo. PLOS Biology 4, e20 (2006).

49. Wicher, D. & Miazzi, F. Functional properties of insect olfactory receptors: ionotropic receptors and odorant receptors. Cell Tissue Res 383, 7–19 (2021).

50. Vulpe, A. et al. An ammonium transporter is a non-canonical olfactory receptor for ammonia. Current Biology 31,3382–3390.e7 (2021).

51. DeGennaro, M. et al. orco mutant mosquitoes lose strong preference for humans and are not repelled by volatile DEET. Nature 498, 487–491 (2013).

52. Couto, A., Arnold, G., Ai, H. & Sandoz, J.-C. Interspecific variation of antennal lobe composition among four hornet species. Sci Rep 11, 20883 (2021).

53. Crawford, J. E. et al. 1206 genomes reveal origin and movement of Aedes aegypti driving increased dengue risk. Science 389, eads3732 (2025).

54. Lozada-Chávez, A. N. et al. Adaptive genomic signatures of globally invasive populations of the yellow fever mosquito Aedes aegypti. Nat Ecol Evol 9, 652–671 (2025).

55. Matthews, B. J., Younger, M. A. & Vosshall, L. B. The ion channel ppk301 controls freshwater egg-laying in the mosquito Aedes aegypti. eLife 8, e43963 (2019).

56. Herre, M. Immunostaining Whole-Mount Olfactory Tissues of Mosquitoes. Cold Spring Harb Protoc 2023, pdb.prot107915 (2023).

57. Cardona, A. et al. TrakEM2 Software for Neural Circuit Reconstruction. PLOS ONE 7, e38011 (2012).

58. Rueden, C. T. et al. ImageJ2: ImageJ for the next generation of scientific image data. BMC Bioinformatics 18, 529 (2017).

59. Riabinina, O. et al. Organization of olfactory centres in the malaria mosquito Anopheles gambiae. Nat Commun 7, 13010 (2016).

60. Kistler, K. E., Vosshall, L. B. & Matthews, B. J. Genome Engineering with CRISPR-Cas9 in the Mosquito Aedes aegypti. Cell Reports 11, 51–60 (2015).

61. Basu, S. et al. Silencing of end-joining repair for efficient site-specific gene insertion after TALEN/CRISPR mutagenesis in Aedes aegypti. Proceedings of the National Academy of Sciences 112, 4038–4043 (2015).

62. Matthews, B. J. et al. Improved reference genome of Aedes aegypti informs arbovirus vector control. Nature 563, 501–507 (2018).

63. Butterwick, J. A. et al. Cryo-EM structure of the insect olfactory receptor Orco. Nature 560, 447–452 (2018).

64. Ellis, K. E. et al. Evolution of connectivity architecture in the Drosophila mushroom body. Nat Commun 15, 4872 (2024).

65. Brooks, M., E. et al. glmmTMB Balances Speed and Flexibility Among Packages for Zero-inflated Generalized Linear Mixed Modeling. The R Journal 9, 378 (2017).

66. Lenth, R. V. et al. emmeans: Estimated Marginal Means, aka Least-Squares Means. (2026).

## References for Supplemental Material

1. Herre, M. et al. Non-canonical odor coding in the mosquito. Cell 185, 3104–3123.e28 (2022).

2. Zhao, Z. et al. Mosquito brains encode unique features of human odour to drive host seeking. Nature 605, 706–712 (2022).

3. David, E. et al. Odorant receptor coexpression and multi-expression in the dengue mosquito. Nat. Commun. 17, (2026).

